# Cas12a-mediated gene drive targeting *doublesex* for population suppression of the malaria mosquito *Anopheles gambiae*

**DOI:** 10.64898/2026.12.23.776533

**Authors:** Akash Sharma, Louise Marston, Lee Phillimore, Katie Willis, Austin Burt, Federica Bernardini, Andrea Crisanti

## Abstract

Gene drive systems engineered to bias their own inheritance in target populations offer a promising strategy for reducing the vectorial capacity and population size of disease vectors. While CRISPR/Cas9-based gene drives have shown substantial potential, expanding the molecular toolkit with alternative endonucleases is critical to mitigating target-site resistance and broadening the range of accessible genomic targets. Here, we report the development and characterisation of the first Cas12a-mediated homing suppression gene drive in the major African malaria vector, *Anopheles gambiae*, targeting a highly conserved sequence within the female-specific exon of the sex-determining gene *doublesex* (*dsx*). We demonstrate that Cas12a-mediated gene drive exhibits temperature-dependent super-Mendelian inheritance, with no significant reduction in egg production, larval output or hatching efficiency among heterozygous females carrying the drive allele. Our findings highlight the potential of Cas12a nuclease for developing gene drive systems to control disease vectors and pests.

## Introduction

Gene drives act as selfish genetic elements that bias their own inheritance and can rapidly spread through populations under controlled laboratory settings, offering a powerful strategy for controlling insect vectors and reducing disease transmission. Homing-based gene drive systems use a germline-expressed transgene endonuclease to copy the drive element into a specific genomic target site, thereby biasing their inheritance in a super-Mendelian fashion. This concept was first proposed nearly two decades ago as a novel approach for population modification or suppression of disease-vector species^1^.

The underlying mechanism of gene drive inheritance relies on the conversion of heterozygous individuals carrying the drive allele into homozygotes for that allele in the germline through homology-directed repair (HDR), a process known as “homing”. For optimal efficiency and target specificity, endonuclease-mediated cleavage and subsequent HDR are ideally restricted to pre-meiotic germline cells^1,2^. While HDR facilitates precise copying of the drive allele, alternative error-prone DNA repair pathways, such as non-homologous end joining (NHEJ), frequently generate insertions or deletions (indels) at the target site, resulting in mutations that can prevent further recognition and cleavage by the nuclease. The emergence of such resistant alleles represents a major challenge to the long-term efficacy of gene-drive system^3,4^.

Gene drive systems for malaria vector control aim either to reduce pathogen transmission or to suppress mosquito population^5,6^. Population suppression can be achieved by disrupting genes required for female fertility or development, resulting in reduced reproductive output over successive generations. A strong candidate target for suppression gene drives is the sex-determining gene *doublesex* (*dsx*) in *An. gambiae,* which is highly conserved and dictates sexual differentiation^7^. Sex-specific alternative splicing of *dsx* produces distinct male- and female-specific isoforms, *dsxM* and *dsxF*, respectively^7^. Targeted disruption of *dsxF* impairs sexual maturation and prevents the development of both primary and secondary female-specific traits in *An. gambiae*^8^. Phenotypic analysis of the resulting homozygous females carrying disruptive mutations in *dsxF* shows an ‘intersex’ sterile phenotype exhibiting both male- and female-specific characteristics^8^. Consequently, Cas9-based homing suppression drives targeting the *dsx* gene have been developed in *An. gambiae* and several other insect species^8–11^. However, the emergence of target-site resistance and unintended fitness costs in heterozygous females carrying the drive allele represent two major barriers limiting the long-term efficacy of *dsx*-targeted suppression gene drives^4,12,13^.

Exploring alternative endonucleases has gained increasing interest due to several unique features that may enhance gene drive performance compared with the widely used *Streptococcus pyogenes* Cas9 (SpCas9)-based systems^14^. Among these endonucleases, LbCas12a (from a *Lachnospiraceae bacterium*) possesses several distinctive features compared to SpCas9, thereby broadening the genome-engineering toolkit available for vector control research. Unlike SpCas9, which requires a dual RNA system consisting of a CRISPR RNA (crRNA, ∼42 nt) and a trans-activating CRISPR RNA (tracrRNA, ∼75-89 nt), LbCas12a utilizes a single, shorter crRNA (∼43-45 nt) for target recognition. This reduced crRNA size in LbCas12a systems is highly beneficial for minimizing the size of multiplexed gene drive constructs. Furthermore, the targeting requirements of SpCas9 and LbCas12a differ significantly: SpCas9 recognises a guanine-rich 5’-NGG-3’ protospacer adjacent motif (PAM) site (where N represents any nucleotide), whereas LbCas12a recognizes a thymine-rich 5’-TTTV-3’ PAM site (where V can be A, C, or G). Although the longer LbCas12a PAM reduces the total number of targetable genomic sites compared to SpCas9, its distinct PAM requirement allows it to target T-rich genomic regions that are inaccessible to SpCas9, significantly expanding the range of potential target sites for gene drive applications^15,16^. Importantly, while SpCas9 generates predominantly blunt-ended double-strand breaks (DSBs) proximal to the PAM sequence, LbCas12a introduces staggered DSBs distal to the PAM. Consequently, repair-induced mutations generated at the LbCas12a cleavage site may leave the original distal PAM intact, allowing repeated target recognition and cleavage by LbCas12a. In contrast, mutations generated at the SpCas9 cleavage site can disrupt the PAM due to its close proximity to the cleavage site, preventing subsequent cleavage of the target allele.

In previous SpCas9-based gene drive targeting *dsx*, a limited number of functional resistant alleles emerged following extensive mutagenesis experiments driven by SpCas9 activity^4^. The unique cleavage characteristics of LbCas12a nuclease could potentially target and cleave these functionally resistant alleles, thereby improving the long-term effectiveness of suppression gene drives.

However, wild-type (WT) LbCas12a nuclease has demonstrated temperature-dependent activity across a diverse range of organisms, including bacteria^17^, yeast^18^, plants^19^, insects (*Drosophila melanogaster*)^14,20^, zebrafish and mammalian cells^21^. To overcome this limitation, engineered LbCas12a variants have been developed to improve nuclease activity and temperature tolerance relative to WT LbCas12a. Although LbCas12a-tths variant, which harbours a single amino acid substitution (D156R), has been shown to exhibit higher mutagenesis rates than WT LbCas12a, its ability to mediate super-Mendelian inheritance in *Drosophila* remains temperature-dependent^14,20^. Another engineered variant, LbCas12a-Plus, contains three amino acid substitutions (D156R, R883K, and R887A) that enhance its on-target nuclease activity and specificity compared to WT LbCas12a^22^.

In this study, we investigated whether these engineered LbCas12a variants could mediate gene drive activity in *An. gambiae* and whether this activity is temperature-dependent. Two *LbCas12a-tths* based constructs: *LbCas12a-AgCO^dsx^* (*An. gambiae*-codon optimised LbCas12a with D156R point mutation) and *LbCas12a-tths^dsx^* (non-codon optimised with D156R point mutation) were designed to assess the effect of this temperature-sensitive point mutation on gene drive efficiency. Meanwhile, the LbCas12a-Plus variant, *LbCas12a-Plus^dsx^* (non-codon optimised carrying D156R, R883K, and R887A mutations), was used to evaluate the potential synergistic effects of these combined mutations on on-target and temperature-dependent gene drive activity.

We report that LbCas12a nucleases, targeting a highly conserved site (*dsx*-T1) within the female-specific exon of *dsx*, induce DSBs and promote HDR in the germline of *An. gambiae*, fulfilling a critical requirement for homing gene drive systems. Furthermore, *An. gambiae* codon-optimised *LbCas12a-AgCO^dsx^* gene drive demonstrates temperature-dependent high super-Mendelian inheritance.

This study presents the first Cas12a-mediated homing suppression gene drive that converts genetic females into sterile ‘intersex’ individuals without significantly reducing egg production or larval output in heterozygous *dsxF^CRISPRh/+^* females in *An. gambiae*. Mathematical modelling of *LbCas12a-AgCO^dsx^* gene drive at different temperature ranges of 23°C, 26°C, and 29°C suggests temperature-dependent spread and highlights its potential for effective population suppression.

## Results

### Cas12a-mediated gene drive targeting the *dsx* gene

To evaluate the potential of Cas12a-based gene drives in *An. gambiae,* we designed CRISPR/LbCas12a constructs to target the coding sequence of the female-specific exon 5 of *dsx* at the boundary with intron 4 (Fig. 1a). We generated three distinct stable transgenic strains of *LbCas12a*, each using different variants of LbCas12a: *LbCas12a-AgCO^dsx^* (*An. gambiae*-codon optimized LbCas12a with D156R point mutation), *LbCas12a-tths^dsx^* (non-codon optimised LbCas12a with D156R point mutation) and *LbCas12a-Plus^dsx^* (non-codon optimised LbCas12a with D156R, R883K and R887A mutations) (Fig. 1b and 1c).

**Fig. 1.**
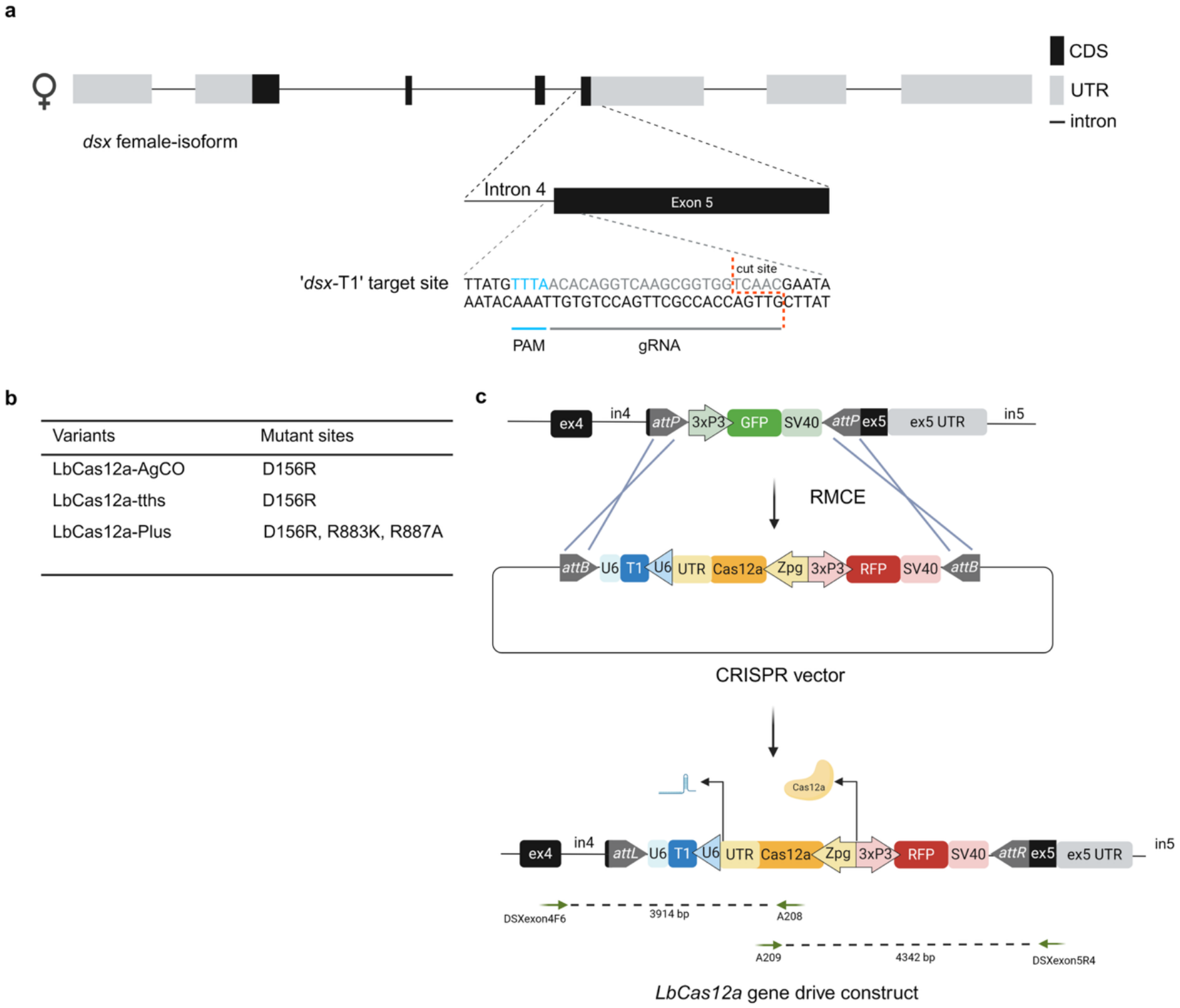
Design and generation of the *LbCas12a-AgCO^dsx^* gene drive targeting *dsx* female isoform. **(a)** A suitable LbCas12a target site (*dsx*-T1) is located at the 5’ of the highly conserved female-specific exon 5. Black and grey boxes show the relative position of CDS and UTR sequences, respectively while straight line identified as intron. The Cas12a guide RNA (gRNA) (in gray) is designed to target the intron 4–exon 5 boundary. The protospacer-adjacent motif (PAM) is highlighted in light blue, and a dashed line (in red) indicates the expected staggered cut site. CDS = coding sequence, UTR = untranslated region. **(b)** Summary of amino acid substitutions present in three different LbCas12a variants: LbCas12a-AgCO, LbCas12a-tths and LbCas12a-Plus. All variants carry the temperature-sensitive D156R substitution, whereas LbCas12a-Plus variant contains two additional R883K and R887A substitutions previously reported to enhance nuclease activity and specificity. **(c)** Schematic representation of construct cassette exchange. A *dsx* docking line, which contains a GFP transcription unit under the control of the 3xP3 promoter (light and dark green) flanked by two *attP* docking sites (light gray) inserted at the target *dsx* locus was used to direct the insertion of LbCas12a variants gene drive constructs containing three transcription units: i) LbCas12a nuclease under the control of *zpg* promoter (orange), ii) a gRNA targeting the *dsx* site under the ubiquitous U6 promoter (blue), and (iii) a reporter 3xP3::RFP cassette (red) within two reversible ΦC31 *attB* recombination sequences. Stable *LbCas12a* transgenic strains were generated *in vivo* using the ΦC31 RMCE within the *dsx* docking line.

For each strain, the respective LbCas12a nuclease was cloned into a single vector containing the following components: (a) the LbCas12a variants (LbCas12a-AgCO, LbCas12a-tths and LbCas12a-Plus) under the control of the mosquito germline-specific *zero population growth* (*zpg*) promoter and terminator, (b) a ubiquitously expressed *An. gambiae* U6snRNA promoter driving a gRNA (guide RNA) targeting the intron 4-exon 5 boundary within the *dsx*; and (c) a transcription unit containing the RFP marker gene under the control of the *3xP3* promoter (Fig. 1c). The LbCas12a gene drive constructs were inserted at the *dsx*-T1 target site via ΦC31 recombinase-mediated cassette exchange (RMCE) into an established docking strain which contain a GFP marker knock-in cassette flanked by *attP* sites at the 5′ intron-exon boundary of the female-specific exon 5 of *dsx*, which disrupted the coding sequence and prevented the formation of a functional female-specific transcript, *dsxF*.

Comparative pairwise nucleotide alignments revealed the sequence identity and precise mapping of engineered amino acid substitutions across the three LbCas12a variants (Supplementary Fig. 1a, b, c). The alignment of LbCas12a-AgCO with LbCas12a-tths and LbCas12a-Plus showed 85.8% and 85.6% sequence identity, respectively (Supplementary Fig. 1a, b). LbCas12a-tths and LbCas12a-Plus exhibited 99.9% sequence identity (Supplementary Fig. 1c).

Irrespective of the construct examined, females homozygous for the disrupted *dsx* allele (*dsxF^CRISPRh/CRISPRh^*) showed a sterile intersex phenotype characterised by the presence of male-like palps and dorsally rotated claspers, along with the absence of female-specific cerci. The homozygous males (*dsxF^CRISPRh/CRISPRh^*) as well as all heterozygous individuals (*dsxF^CRISPRh/+^*) showed normal sexual dimorphic morphology (Supplementary Fig. 2).

### Cas12a-mediated *dsx* gene drive promotes temperature-dependent super-Mendelian inheritance

To assess the activity of the three LbCas12a variants in the *An. gambiae* germline, we performed genetic crosses between heterozygous *dsxF^CRISPRh/+^* males and WT females over ten successive generations (G2 to G11), tracking inheritance of the RFP-linked drive allele in the resulting progeny. The *LbCas12a-AgCO^dsx^,* showed the highest activity at the *dsx* target site, with a mean inheritance rate of 89.9% ± 4.9% (mean ± SD) (Supplementary Fig. 3a). In contrast, *LbCas12a-tths^dsx^* and *LbCas12a-Plus^dsx^* showed substantially lower inheritance rates, with mean values of 63.1% ± 8.1% (mean ± SD) and 55.1% ± 8.7% (mean ± SD), respectively (Supplementary Fig. 3b, c). All crosses were conducted in a cubicle maintained at approximately (∼) 26°C under standard insectary conditions.

To investigate whether temperature influences LbCas12a-mediated drive inheritance, as previously reported in *Drosophila*^14^, we selected the *LbCas12a-AgCO^dsx^* strain, which exhibited the highest inheritance rate at ∼26°C, for conducting a comprehensive phenotypic assessment. Given that fitness costs in heterozygous female carriers represent a major bottleneck for suppression gene drives targeting *dsx*^4,8–11^, we assessed *LbCas12a-AgCO^dsx^* strain mating success, egg-laying rates, the combined proportion of unmated and dead females, drive inheritance and reproductive output in crosses involving heterozygous (*dsxF^CRISPRh/+^*) *LbCas12a-AgCO^dsx^* males or females and their WT counterparts at three constant temperatures (23°C, 26°C, and 29°C) in an incubator.

Crosses involving heterozygous *dsxF^CRISPRh/+^* females showed lower mating success compared with WT controls across all three temperatures, particularly at 23°C, whereas crosses involving heterozygous *dsxF^CRISPRh/+^* males showed mating success broadly comparable to WT controls (Supplementary Fig. 4a). Egg-laying rates were generally similar across genotypes at 29°C and 26°C, except for a reduction in crosses involving heterozygous *dsxF^CRISPRh/+^* males at 23°C (Supplementary Fig. 4a). The combined proportion of unmated and dead females was higher in crosses involving heterozygous *dsxF^CRISPRh/+^* females at all temperatures, particularly at 23°C (Supplementary Fig. 4b).

At 29°C, the *LbCas12a-AgCO^dsx^* gene drive exhibited the highest inheritance rates of 87.7 ± 2.7 s.e.m. (n=29) in heterozygous *dsxF^CRISPRh/+^* males and 97.2 ± 1.6 s.e.m. (n=19) in heterozygous *dsxF^CRISPRh/+^* females. At 26°C, the inheritance rates were 80.7 ± 2.8 s.e.m. (n=29) and 93.7 ± 3.1 s.e.m. (n=16) for heterozygous *dsxF^CRISPRh/+^* males and females, respectively. Notably, at 23°C, the inheritance rates further declined to 72.2 ± 2.5 s.e.m. (n=15) and 80.5 ± 4.0 s.e.m. (n=14) in heterozygous *dsxF^CRISPRh/+^* males and females, respectively. These results indicate that *in vivo LbCas12a-AgCO^dsx^* drive activity is dependent on temperature (Fig. 2).

**Fig. 2.**
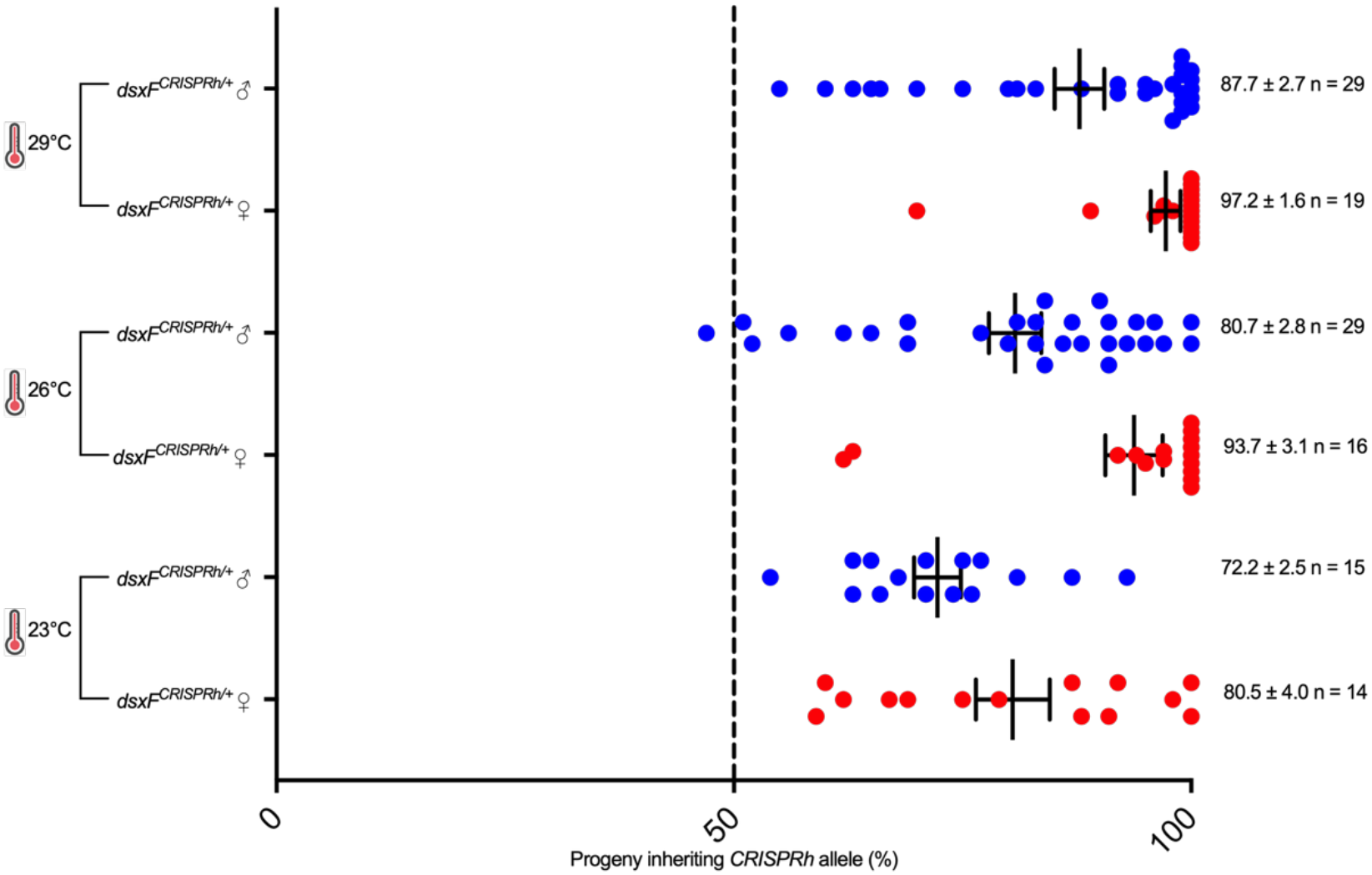
Transmission rate of *LbCas12a-AgCO^dsx^* gene drive at different temperatures. To assess the activity of Cas12a at different temperatures, transmission rates of *LbCas12a-AgCO^dsx^* gene drive construct were measured at 29°C, 26°C, and 23°C. Heterozygous *dsxF^CRISPRh/+^* males and females, which inherited the *dsxF^CRISPRh^* allele paternally, were crossed to WT males and females. At 29°C, *LbCas12a-AgCO^dsx^* gene drive showed a transmission rate of 87.7 ± 2.7 (n=29) in heterozygous *dsxF^CRISPRh/+^* males and 97.2% ± 1.6 (n=19) in heterozygous *dsxF^CRISPRh/+^* females. At 26°C, transmission rates were lower, at 80.7% ± 2.8 (n=29) and 93.7% ± 3.1 (n=16) for heterozygous *dsxF^CRISPRh/+^* males and females, respectively. At 23°C, the transmission rates further decreased to 72.2% ± 2.5 (n=15) and 80.5% ± 4.0 (n=14) in heterozygous *dsxF^CRISPRh/+^* males and females, respectively. Each dot in the scatter plot represents the progeny derived from a single female. Transmission rates were determined by visually scoring offspring for the presence of the RFP marker linked to the *dsxF^CRISPRh^* allele. The dotted line indicates the expected Mendelian inheritance. Mean s.e.m. values and size of each sample (n) for each specific temperature: 29°C, 26°C, and 23°C are mentioned. Source data are available in the accompanying Source Data f

To assess reproductive output, we quantified egg production, larval output or hatching rate. At both 29°C (Fig. 3a) and 26°C (Fig. 3b), heterozygous *dsxF^CRISPRh/+^* males and females showed no significant difference in egg production or larval output compared to WT controls (p > 0.05). Similarly, at 23°C, heterozygous *dsxF^CRISPRh/+^* females showed no significant reduction in egg production or larval output (p > 0.05; Fig. 3c). In contrast, heterozygous *dsxF^CRISPRh/+^* males reared at 23°C exhibited significantly reduced egg production (p = 0.0014) and larval output (p = 0.0092) compared to WT counterparts (Fig. 3c). Assessment of hatching rates across all three temperature ranges showed that heterozygous *dsxF^CRISPRh/+^* males and females showed no significant reduction in hatching efficiency relative to WT controls (Fig. 3d). Together, these results demonstrate that the *LbCas12a-AgCO^dsx^* gene drive biases inheritance in a temperature-dependent manner without significantly reducing egg production, larval output or hatching efficiency in heterozygous *dsxF^CRISPRh/+^* females at any of the three temperatures tested (Fig. 2, Fig. 3).

**Fig. 3.**
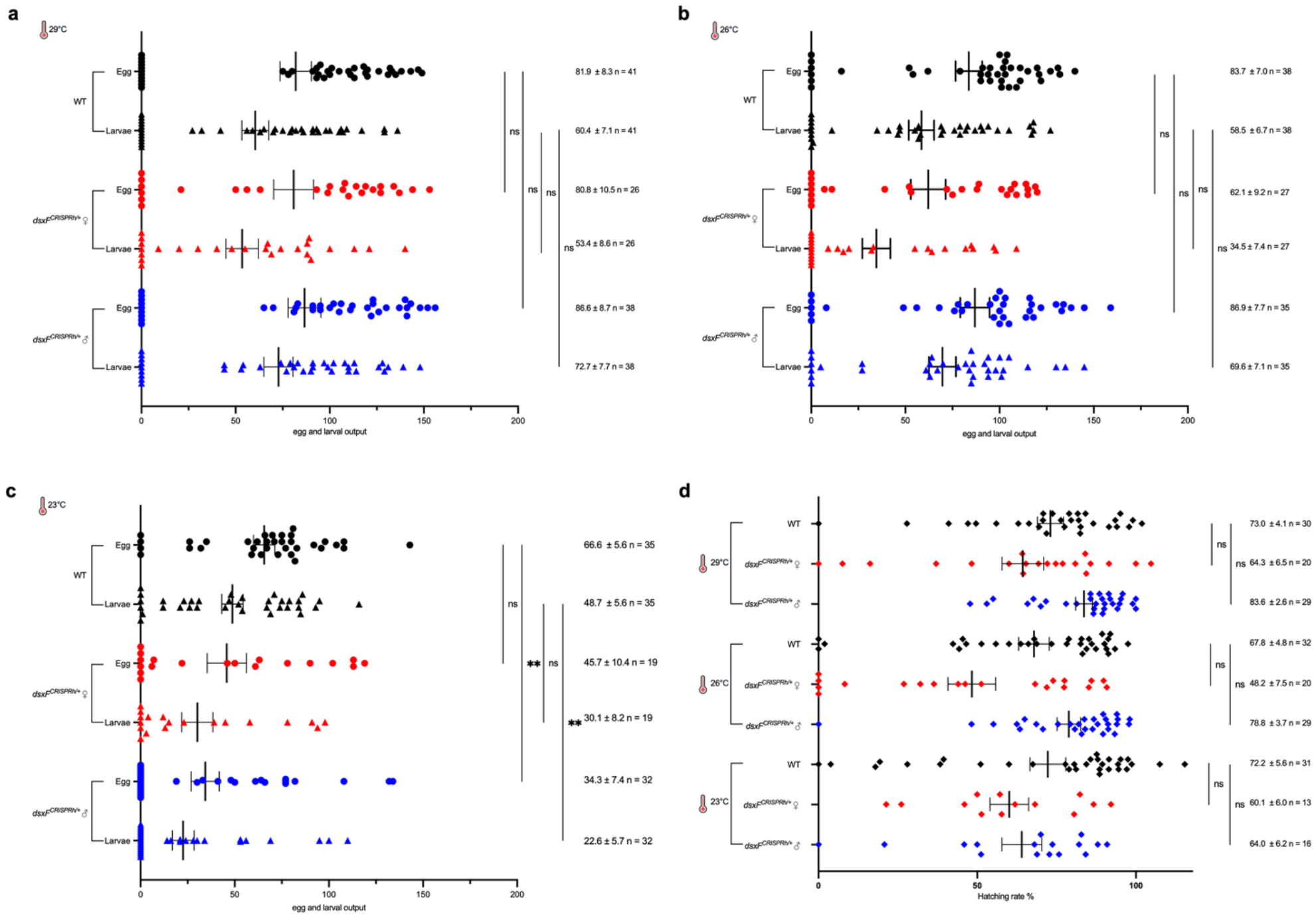
Fertility assessment of heterozygous *dsxF^CRISPRh/+^* male and female individuals carrying *LbCas12a-AgCO^dsx^* gene drive construct. (a-c) Egg and larval output of heterozygous *dsxF^CRISPRh/+^* male and female individuals that inherited the *dsxF^CRISPRh^* allele from males were crossed with WT male and female mosquitoes to investigate the impact of the *LbCas12a-AgCO^dsx^* construct on the reproductive fitness at three different temperatures 29°C (a) 26°C (b) and 23°C (c). (a-b) At both 29°C and 26°C, no significant differences in larval output were observed between gene drive carriers and WT mosquitoes (ns = not significant). (c) At 23°C, heterozygotes *dsxF^CRISPRh/+^* females showed no significant reduction in larval output compared to WT females (ns = not significant), whereas heterozygotes *dsxF^CRISPRh/+^* males exhibited a significant decrease in egg output (p = 0.0014; ** = significant) and larval output (p = 0.0092; ** = significant). (d) Hatching rates were assessed for crosses involving heterozygous males and females carrying *dsxF^CRISPRh/+^* and WT counterparts at 29°C, 26°C, and 23°C. Scatter dot plots show the reproductive output produced by individual females following a single blood meal. Data are presented as mean ± s.e.m. and the corresponding sample size (n) are indicated for each cross for each group. Egg and larval output were compared to the appropriate WT control using the Kruskal-Wallis non-parametric and Dunn’s multiple comparison tests; “ns” indicates no significant difference (p>0.05) compared to the respective WT control at each temperature. Source data are available in the accompanying Source Data file.

To evaluate the cleavage efficiency and NHEJ repair outcomes at the *dsx*-T1 target site, we performed pooled amplicon sequencing on non-drive (RFP-negative) progeny that were exposed to the LbCas12a nuclease from each of the three transgenic strains reared at ∼26°C: the high-transmission *LbCas12a-AgCO^dsx^* strain, and the lower-transmission *LbCas12a-tths^dsx^* and *LbCas12a-Plus^dsx^* strains (Supplementary Fig. 5a). Amplicon sequencing analysis of the *dsx*-T1 target site in the *LbCas12a-AgCO^dsx^* strain revealed that vast majority of reads (>97%) were unmodified or WT (Supplementary Fig. 5b, c). A small fraction of reads contained NHEJ-mediated large deletions ranging from 9 to 22 bp at the cut site. Similarly, *LbCas12a-tths^dsx^* and *LbCas12a-Plus^dsx^* strains showed 97.95% and 97.93% unmodified reads, respectively, with no detectable indels at the cut site among the sampled RFP-negative individuals (Supplementary Fig. 5b, d, e). Together, these results indicate a predominant repair via HDR at the *dsx*-T1 site, with minimal evidence of NHEJ-induced mutations, consistent across all tested LbCas12a variants (Supplementary Fig. 5b-e).

### Temperature-dependent dynamics of drive allele and population suppression

A deterministic mathematical model incorporating inheritance rates across different temperatures and observed probability of pupal lethality obtained from experimental assessment was utilised to predict the dynamics of spread of *LbCas12a-AgCO^dsx^* construct at different temperatures (Supplementary Tables 1 and 2). As shown in Fig. 4a, the frequency of the drive allele in zygotes increased over time across all simulated temperatures. However, the rate at which the drive allele spread was markedly dependent on temperature. At 29°C (red line), the drive allele rapidly approached fixation, reaching a frequency greater than 0.95 within approximately 15 generations. A similar rapid spread was observed at 26°C (purple line), with the drive allele frequency nearing fixation slightly later than at 29°C. In contrast, at 23°C (blue line), the drive allele spread considerably slower and ultimately plateaued at a lower equilibrium frequency of approximately 0.8. At each temperature, the equilibrium frequency of the drive allele was reached when the transmission distortion caused by homing was balanced by the fitness costs of the construct; lower temperature-dependent homing rates resulted in correspondingly lower equilibrium frequencies (Fig. 4a).

**Fig. 4.**
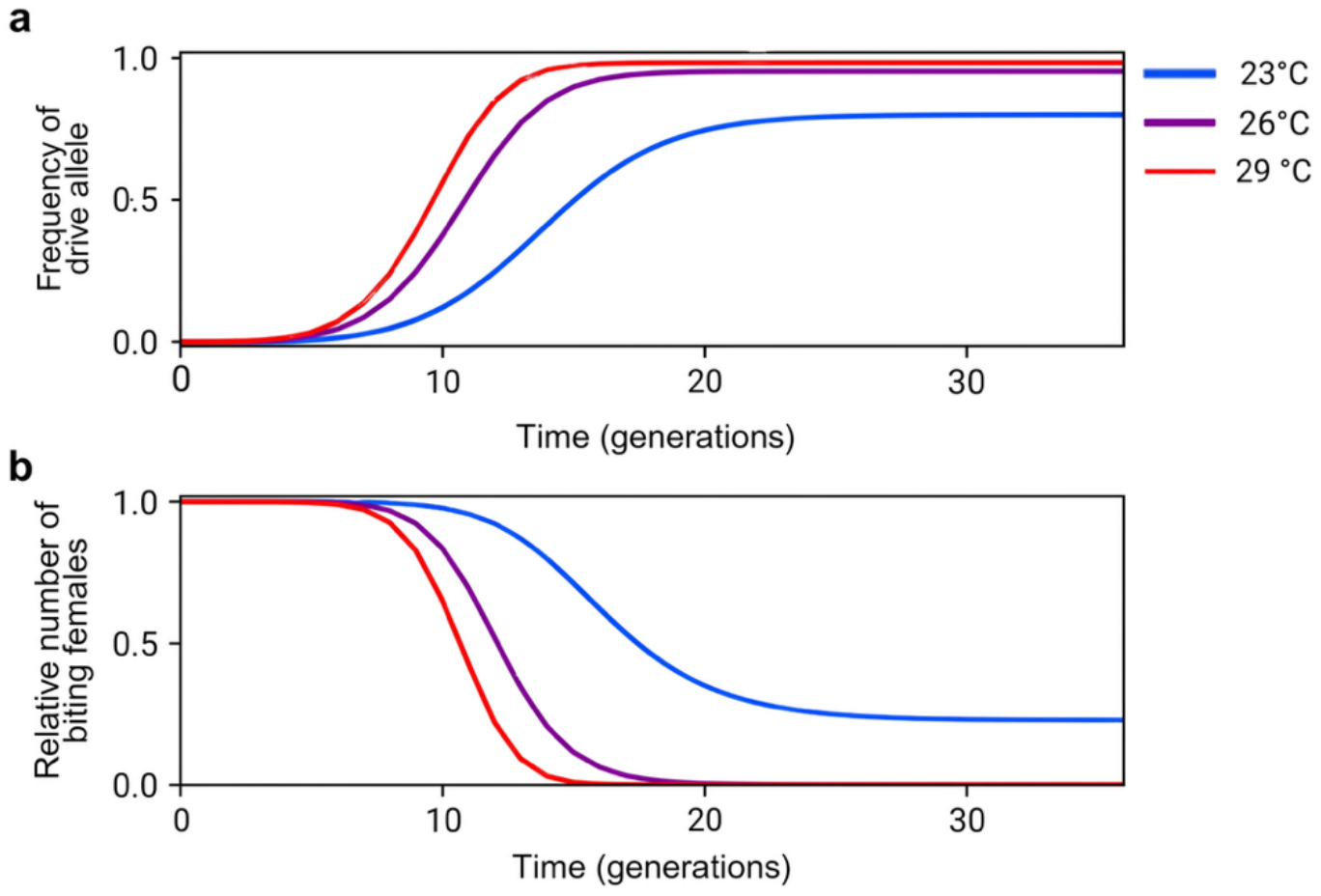
Population suppression modelling of the *LbCas12a-AgCO^dsx^* drive allele at different temperatures (blue, purple and red lines). The simulation shows (a) the frequency of the drive allele (top) and (b) the relative number of biting females (bottom) following a single release of the drive allele in heterozygous *dsxF^CRISPRh/+^* males at 1% initial allele frequency. The model incorporated drive inheritance and fitness parameters based on empirical observations at three temperatures: 23°C (blue), 26°C (purple) and 29°C (red). The population is assumed to have a net reproductive rate (R_m_) of 6.

The observed differences in drive allele dynamics directly translated into varying degrees of population suppression, as represented by the relative number of biting females (Fig. 4b). At 29°C, the population experienced the most rapid and complete suppression, with the relative number of biting females declining to near zero (less than 0.05 of the initial population) within 15 generations. A similar, highly effective suppression was observed at 26°C, albeit with a slightly delayed onset compared to 29°C, also leading to a near-elimination of biting females. In contrast, at 23°C, the suppression was considerably less efficient. The population decline was much slower, and the relative number of biting females stabilized at approximately 0.2-0.25 of the initial population. Here, the genetic load imposed upon the population was not sufficient to eradicate the population (Fig. 4b). These results suggest that *LbCas12a-AgCO^dsx^* gene drive activity and potential for population suppression are temperature-dependent.

### Evaluation of *LbCas12a-AgCO^dsx^* cleavage efficiency against Cas9-induced *dsx* resistance alleles

Prior work established a comprehensive pipeline to identify, engineer, and test Cas9-induced target-site variants that confer resistance to the suppression gene drive, which targets the female-specific exon of the *dsx* gene in *An. gambiae*^4^. Through this approach, two distinct types of functional resistance alleles were identified and tested: a fully resistant allele, R1 in the *Cas9-R1^dsx^* strain (G→T SNP), which completely blocked gene drive activity, and a partially resistant allele, R3 in the *Cas9-R3^dsx^* strain (C→T SNP), which only partially impaired gene drive activity^4^. Notably, both the R1 and R3 resistance alleles are located within the *LbCas12a-AgCO^dsx^* gRNA target sequence, specifically at nucleotide positions 12 and 13 relative to the PAM and positioned adjacent to the *LbCas12a-AgCO^dsx^* cleavage site (Supplementary Fig. 6a, c).

To determine whether Cas9-generated resistant alleles remained susceptible to cleavage by LbCas12a, we evaluated the activity of *LbCas12a-AgCO^dsx^* against the R1 and R3 alleles, leveraging LbCas12a distinct 5’-TTTV-3’ PAM requirement and staggered cleavage mechanism. To test this, heterozygous *LbCas12a-AgCO^dsx^* males (RFP/WT) were crossed separately with females from homozygous R1-resistant (*Cas9-R1^dsx^*) and R3-resistant (*Cas9-R3^dsx^*) strains. In G1 generation *LbCas12a-AgCO^dsx^* (RFP/R1) and *LbCas12a-AgCO^dsx^* (RFP/R3) males and females were subsequently crossed to WT individuals. In G2 generation progeny derived from heterozygous *LbCas12a-AgCO^dsx^* (RFP/R1) males and females followed Mendelian ratios, indicating that no homing occurred (Supplementary Fig. 6b). In contrast, G2 progeny from heterozygous *LbCas12a-AgCO^dsx^* (RFP/R3) males and females, displayed super-Mendelian inheritance, demonstrating successful cleavage and homing at the R3 site (Supplementary Fig. 6d).

## Discussion

LbCas12a nuclease carrying the temperature-sensitive D156R substitution has shown high mutagenesis rate and temperature-dependent super-Mendelian inheritance in *Drosophila*^14,20^. To ensure enhanced LbCas12a nuclease expression in *An. gambiae*, we employed *An. gambiae*-specific codon optimization to the D156R carrying LbCas12a variant, generating LbCas12a-AgCO. To evaluate the germline activity of this temperature-sensitive, codon-optimised nuclease in *An. gambiae*, we conducted *in vivo* experiments targeting a conserved site within the female-specific exon 5 of the *dsx* using *LbCas12a-AgCO^dsx^*. We also tested two other non-codon optimised LbCas12a variants, *LbCas12a-tths^dsx^*^14,20^ and *LbCas12a-Plus^dsx^*^22^, which target the same *dsx* site as *LbCas12a-AgCO^dsx^*. The *LbCas12a-tths^dsx^* contains the D156R point mutation, whereas *LbCas12a-Plus^dsx^* carries the three combined substitutions (D156R, R883K and R887A), previously reported to enhance cleavage activity and target specificity in mammalian cells^22^.

We assessed the activity of *LbCas12a-AgCO^dsx^* at three controlled temperature settings in the incubator: 23°C, 26°C, and 29°C. Our findings indicated high transmission rate of the drive allele at 29°C and 26°C, whereas transmission was moderate at 23°C (Fig. 2). However, lower mating success and a higher combined proportion of unmated and dead females suggest fitness costs, particularly at 23°C (Supplementary Fig. 4). Notably, egg production, larval output and hatching efficiency were not significantly reduced in heterozygous females carrying the *dsxF^CRISPRh^* drive allele across any of the tested temperature ranges (Fig. 3). Furthermore, transmission rates in heterozygotes *dsxF^CRISPRh/+^* females were consistently higher than those observed in heterozygotes *dsxF^CRISPRh/+^* males carrying the same *dsxF^CRISPRh^* drive allele (Fig. 2). Such sex-specific differences in germline nuclease activity or DNA repair pathway efficiency have also been reported in other gene drive studies utilizing Cas9 as a germline source^8,12^.

In contrast, the other two LbCas12a variants tested, *LbCas12a-tths^dsx^* and *LbCas12a-Plus^dsx^*, showed minimal germline activity, as indicated by the relatively low and variable inheritance rates observed over several generations at ∼26°C in the cubicle (Supplementary Fig. 3b, c). Our results demonstrate that *An. gambiae* based codon optimisation of *LbCas12a-tths* variant, *LbCas12a-AgCO^dsx^* substantially improves the performance of Cas12a-mediated gene-drive in *An. gambiae*.

To estimate the level of suppression in a wild population following a simulated release of a homing drive, we use a population dynamics and genetics model following that of Burt and Deredec^23^. Our deterministic simulations reveal that temperature significantly influences the efficacy of *LbCas12a-AgCO^dsx^* homing gene drive. Higher temperatures (29°C and 26°C) led to a rapid spread of the drive allele, achieving near fixation within 15-20 generations, and resulted in rapid and nearly complete population suppression (relative biting females approaching zero). At 23°C, the drive allele propagated at a slower rate, achieving a lower equilibrium frequency of approximately 0.8, which resulted in less effective population suppression (stabilizing around 20-25% of initial biting females). Higher temperatures enhance *LbCas12a-AgCO^dsx^* cleavage and homing efficiency, whereas lower temperatures diminish these effects, which limits homing conversion and slows allele propagation. Our modelling data show that temperature-dependent dynamics of drive allele propagation could potentially suppress the target mosquito population (Fig. 4).

While CRISPR-based gene drives offer a promising strategy for controlling disease vectors such as mosquitoes, the strong selective pressure imposed by these drives can lead to the emergence of target-site resistance alleles, potentially undermining their long-term effectiveness. We previously showed that for the Cas9-based gene drive targeting the *dsx*-T1 site, functional resistance can arise through single-nucleotide substitutions, such as the fully resistant R1 and partially resistant R3 alleles, which prevent Cas9 cleavage while retaining *dsx* gene function^4^. An alternative nuclease, such as LbCas12a, offers a potential strategy to target these resistance alleles due to its unique PAM requirement and overhang-generating cleavage mechanism compared to Cas9. We therefore assessed whether the *LbCas12a-AgCO^dsx^* drive could cleave the Cas9 R1 and R3 resistance alleles located at nucleotide positions 12 and 13, respectively, relative to the PAM in the LbCas12a target sequence. We found that LbCas12a failed to cleave the R1 allele present in the *Cas9-R1^dsx^* strain, resulting in inheritance rates consistent with Mendelian transmission (Supplementary Fig. 6b). In contrast, the strong inheritance bias observed against the R3 allele present in the *Cas9-R3^dsx^* strain demonstrated successful cleavage and homing (Supplementary Fig. 6d). The inability of LbCas12a to cleave the R1 allele while efficiently cleaving R3 allele may reflect the positional dependence of mismatch tolerance relative to its PAM, as single-nucleotide mismatches within the LbCas12a target sequence can substantially reduce or abolish its cleavage activity^24,25^. These findings highlight the importance of considering the positional mismatch sensitivity of LbCas12a when designing gRNAs to target a specific site, or in this case, to cleave the Cas9 R1 and R3 resistance alleles. More broadly, our results suggest that Cas12a-based gene drives could potentially be deployed as a second-wave intervention in populations where Cas9-based drives have stalled due to resistance, thereby restoring drive efficacy, provided that gRNA design in gene drives accounts for mismatch tolerance.

Furthermore, the 3’ PAM site for SpCas9 is located 3 base pairs downstream from its DNA cleavage site and lies within the PAM-proximal seed region, which is less tolerant to sequence variation. Consequently, indels generated by error-prone NHEJ repair pathway at the SpCas9 cleavage site or the adjacent PAM can abolish the PAM sequence, preventing subsequent cleavage by the Cas9/gRNA complex. This can halt the spread of the gene drive. In contrast, the 5’ PAM site for LbCas12a is positioned 18-23 base pairs upstream of its staggered cleavage site^26^. This distal position of the PAM from the LbCas12a cleavage site implies that small NHEJ-induced indels are less likely to disrupt PAM recognition. This could potentially allow repeated cleavage of the target site in Cas12a-mediated gene drives^27^, which may delay the emergence of resistance alleles and improve the propagation of the gene drive into target populations.

Cas9 multiplexing strategies, which require multiple independent guide RNA (gRNA) expression cassettes for each target—including Pol III promoters (e.g., U6), terminators, and the gRNA scaffold—inherently carry a higher risk of molecular instability, particularly due to intramolecular recombination within the repetitive elements of the gene drive construct^28,29^. Such recombination events may result in the loss of some drive construct components or the generation of non-functional constructs, potentially inactivating the drive or reducing its stability over successive generations^4^. In contrast, LbCas12a possesses intrinsic RNase activity that enables the processing of multiple crRNAs from a single transcript. This self-processing capability of LbCas12a facilitates the multiplexing of guide RNAs seamlessly, allowing the simultaneous targeting of multiple genomic sites, a strategy to mitigate the target site resistance in multiplexed gene drives. LbCas12a crRNA array architecture might reduce the likelihood of intramolecular recombination between multiple gRNA cassettes which could potentially lower the drive construct’s molecular instability and may simplify the design of multiplexed gene drives. These distinct characteristics position LbCas12a nuclease as a compelling tool for engineering more efficient and resistance-resilient gene drives: however, further empirical data are required to confirm whether these advantages translate into increased long-term stability and improved performance in vector population suppression or modification strategies.

Population suppression and self-limiting gene drives can be harnessed to propagate desirable genetic traits, such as reducing reproductive capacity or biasing sex ratio within disease vector populations for sustainable genetic control. The development of orthogonal CRISPR systems based on Cas9 and Cas12a nucleases could expand the genetic interventions toolkit. Indeed, a dual gene drive system employing Cas9 and Cas12a has been shown to achieve simultaneous super-Mendelian inheritance of two independent genetic elements in *Drosophila*, demonstrating that distinct CRISPR endonucleases can function concurrently within the organism^14^. We hypothesize a strategy that combines two distinct homing suppression drives, one based on Cas9 and the other on Cas12a, each targeting different female fertility or essential genes in mosquitoes. Such a dual-nuclease approach could potentially increase overall drive efficiency and mitigate the emergence of resistance alleles within the same population.

Furthermore, a recent study demonstrated a temperature-sensitive Cas12a-based precision-guided sterile insect technique (pgSIT) system in *Drosophila*, in which a single transgenic strain carrying both Cas12a and guide RNAs targeting male sterility and female viability was activated by elevated temperature to produce sterile males and eliminate females^30^. Given the efficient germline and temperature-dependent activity of LbCas12a demonstrated in the present study, analogous Cas12a-based pgSIT systems could potentially be developed in mosquitoes. Additionally, Cas12a-mediated homing gene drive could be integrated with other genetic control strategies, such as the Y chromosome-linked genome editor (YLE)^31^ sex-distorter systems^32,33^ and split gene drives^9,34^, to develop synergistic and self-limiting approaches for vector control.

Overall, our study demonstrates that Cas12a-mediated homing gene drives hold significant potential for developing suppression and modification gene drive systems in *An. gambiae*, offering a promising avenue for controlling vector-borne diseases.

## Methods

### Mosquito maintenance and embryonic microinjection

Mosquitoes were reared under standard conditions at (26 ± 2°C, 65 ±10% relative humidity) in the cubicle. Phenotypic assays were performed at constant temperature of 23°C, 26°C, and 29°C (65% humidity) in an incubator. Adult mosquitoes were fed on a 10% glucose solution and females were blood-fed with bovine blood using a Hemotek membrane feeding system. Mosquito embryo microinjections were performed according to previously established protocols^35^.

### Plasmid design for LbCas12a nuclease variants

To generate gene drive constructs for each LbCas12a nuclease variant (LbCas12a-AgCO, LbCas12a-tths and LbCas12a-Plus), we modified the parental plasmid p17410^8^. These constructs were designed for ΦC31 RMCE and contained the following elements: LbCas12a variant sequence driven by the germline-specific *zpg* promoter, gRNA targeting the intron 4-exon 5 boundary of the *dsx* gene (spacer: 5’-ACACAGGTCAAGCGGTGGTCAAC-3’) under the control of the ubiquitous U6 promoter and a 3xP3::RFP fluorescent reporter cassette. The transgene cassette was flanked by reversible ΦC31 *attB* recombination sites to facilitate site-specific genomic integration.

### Generation of *LbCas12a* transgenic strains targeting *dsx*

To generate the *LbCas12a* gene drive strains, we utilized a previously described *An. gambiae* GFP-linked ‘docking line’ carrying a 3xP3::GFP transcription unit flanked by two *attP* sites for site-specific integration^8^. The three *dsxF^CRISPRh^*(‘homing’) gene drive constructs *LbCas12a-AgCO^dsx^, LbCas12a-tths^dsx^* and *LbCas12a-Plus^dsx^* contained all necessary drive elements with two reverse *attB* sites at both 5’ and 3’ ends to generate the resulting LbCas12a drive strains. Freshly laid embryos were aligned and injected with a mixture containing one of three modified LbCas12a gene drive constructs (*LbCas12a-AgCO^dsx^*, *LbCas12a-tths^dsx^* and *LbCas12a-Plus^dsx^*) and a ΦC31 integrase helper plasmid, each at a concentration of 300 ng/μL. The ΦC31 integrase facilitated site-specific recombination between the plasmid’s *attB* sites and the genomic *attP* docking sites, enabling RMCE-mediated integration of the transgenic cassette^36^. Following microinjection, surviving G0 larvae were initially screened for the transient RFP expression. Upon reaching adulthood, these individuals were outcrossed to WT mosquitoes. The resulting G1 progeny were then screened for successful RMCE events by identifying individuals that exhibited RFP fluorescence and lacked GFP fluorescence, using a fluorescence microscope (Nikon, Eclipse TE200). We recovered seven G1 transgenic individuals for *LbCas12a-AgCO^dsx^*, two G1 transgenics for *LbCas12a-tths^dsx,^* and four for *LbCas12a-Plus^dsx^*. Molecular analysis of all G1 transgenic individuals from these three different transgenic strains verified that gene drive constructs *LbCas12a-AgCO^dsx^*, *LbCas12a-tths^dsx^* and *LbCas12a-Plus^dsx^* were successfully integrated into the *dsx* docking site. The RMCE integration of the transgenes occurred in a reverse orientation with respect to the endogenous *dsx* gene (Supplementary Fig. 7).

### Phenotypic characterization of intersex phenotype of the *LbCas12a-AgCO^dsx^* strain

We intercrossed G0, heterozygous *dsxF^CRISPRh/+^* males and females of *LbCas12a-AgCO^dsx^* strain. Homozygous G1 females were selected based on increased RFP fluorescence intensity compared with heterozygotes. Adult homozygous females exhibiting intersex morphologies were anesthetized on ice for 5 min and subsequently transferred to a glass slide containing phosphate-buffered saline (PBS) for processing. External morphology was analysed using an Olympus MVX10 stereomicroscope; for profile-view imaging, the legs were removed to provide an unobstructed view of the thoracic and abdominal segments. WT males and females were used as anatomical controls.

### Phenotypic assays of *LbCas12a-AgCO^dsx^* strain

To evaluate the temperature-dependent inheritance and relative fertility of *LbCas12a-AgCO^dsx^* strain, we conducted phenotypic assays across three temperature conditions: 23°C, 26°C, and 29°C (each maintained at 65% humidity) within an incubator. These three different temperatures were selected based on findings that LbCas12a activity in *Drosophila* germline is temperature-sensitive^14^. Additionally, the 23°C range is due to the influence lower temperatures may have on mating, while temperatures above 29°C could lead to mortality during the pupal stage. The 26°C range is an average temperature used to rear mosquitoes in our insectary cubicle. For each temperature cohort, groups of 60 heterozygous *dsxF^CRISPRh/+^* males and females were mated with an equal number of WT mosquitoes for five days. Following mating, females were blood-fed with bovine blood via a Hemotek membrane feeding system. A minimum of 40 blood-fed females per group were then allowed for oviposition in a cup individually. The resulting larval progeny from each individual female were counted to assess fertility and screened for RFP fluorescence (linked to the *dsxF^CRISPRh/+^* allele) to determine the transmission rates using an Olympus MVX10 stereomicroscope. Females that oviposited but failed to produce progeny and females that did not oviposit, both of which had no sperm in their spermathecae upon dissection, were excluded from the analysis. Mating success was assessed by examining sperm presence in the spermathecae, while egg-laying rates were determined from the proportion of females that oviposited following blood feeding. Unmated and dead females were recorded as separate categories and analysed together to assess their combined proportion within each experimental group. The same procedure was performed using WT females as a baseline control. Statistical analyses were performed using GraphPad Prism (v11.1.0; GraphPad Software, USA). Differences in fertility and inheritance across genotypes were assessed using the Kruskal-Wallis test.

### Genetic crosses of *LbCas12a-AgCO^dsx^* strain with *Cas9-R1^dsx^* and *Cas9-R3^dsx^* strains

To evaluate the impact of LbCas12a target-site mismatches on its cleavage efficiency, we performed genetic crosses using two established Cas9-resistant *dsx* strains *Cas9-R1^dsx^* and *Cas9-R3^dsx^*. In the G0 generation, 50 heterozygous *LbCas12a-AgCO^dsx^* males (RFP/WT) crossed with 50 homozygous *Cas9-R1^dsx^* females (R1/R1) for 5 days. A similar crossing scheme was setup using 50 heterozygous *LbCas12a-AgCO^dsx^* males (RFP/WT) crossed with 50 homozygous *Cas9-R3^dsx^* females (R3/R3). From the resulting G1 progeny, individuals *LbCas12a-AgCO^dsx^* (RFP/R1 or RFP/R3) carrying the drive allele *dsxF^CRISPRh/+^* (as RFP-positive) in trans-heterozygosity with the resistant allele (R1 or R3) were randomly selected and sexed at the pupal stage. These G1 males and females with genotypes RFP/R1 or RFP/R3 respectively were subsequently crossed to WT mosquitoes of the opposite sex to produce G2 progeny. Transmission frequencies were evaluated in the G2 progeny by scoring RFP expression (RFP-positive or RFP-negative) using an Olympus MVX10 stereomicroscope. For G0 and G1 crossing scheme, female mosquitoes were blood-fed with bovine blood using a Hemotek membrane feeding system. Two days post-feeding, each cage was provided with a 300-mL beaker containing water and lined with filter paper for oviposition. Females were allowed up to 24 h to deposit eggs in the beaker, which were then collected and reared under standard conditions.

### Deep pooled amplicon sequencing

To characterize the cell repair outcome resulting from LbCas12a-mediated cleavage in the germline of mosquitoes, we performed deep sequencing (Illumina, GENEWIZ) of the *dsx* target site in non-drive progeny. G0 heterozygous *dsxF^CRISPRh/+^* males for each LbCas12a variant (*LbCas12a-AgCO^dsx^*, *LbCas12a-tths^dsx^* and *LbCas12a-Plus^dsx^*) were crossed to WT females separately. From the resulting G1 offspring, individuals (RFP-negative) lacking the drive construct were collected for pooled amplicon sequencing. These individuals represent alleles that were potentially targeted by LbCas12a in the G0 germline that underwent NHEJ-mediated repair rather than HDR. Genomic DNA was extracted (Wizard® Genomic DNA Purification Kit, Promega) from pooled RFP-negative G1 mosquitoes. For the *LbCas12a-AgCO^dsx^*, four biological replicates were processed (n=200, n=300, n=300, and n=279), while single replicates (n=200) were used for *LbCas12a-tths^dsx^* and *LbCas12a-Plus^dsx^*. The 291-bp *dsx* target region was amplified via PCR using primers (<u>ACACTCTTTCCCTACACGACGCTCTTCCGATCT</u>ACTTATCGGCATCAGTTGCG & <u>GACTGGAGTTCAGACGTGTGCTCTTCCGATCT</u>GTGAATTCCGTCAGCCAGCA) containing Illumina adapter sequences (underlined). Raw sequencing data were processed and analyzed using CRISPResso2 to quantify the frequencies of WT versus mutated alleles. A cut-off of 0.20% frequency was set to improve the readability of the results.

### Statistical analysis

Statistical analysis was performed as indicated using GraphPad Prism (v11.1.0; GraphPad Software, USA).

## Mathematical modelling

We modelled a single, well mixed, population of infinite size using a deterministic model in discrete time with non-overlapping generations. We allowed for two sexes (male and female), assumed density dependent mortality occurred during the juvenile stage according to the Beverton-Holt model and that the population had an R_m_ of 6. We modelled a single locus with three possible alleles: WT (A1), drive allele (A2) and the product of non-homologous end joining repair that is resistant to cleavage by *LbCas12a-AgCO^dsx^* (A3). Both the drive and NHEJ product were assumed to cause dominant female lethality (or sterility and prevent biting) in the absence of a WT allele and have no fitness costs when heterozygous with a WT (Supplementary Table 1). To model the impact of the drive allele on gamete production we assumed that, in heterozygotes for the drive and WT, the WT allele was cleaved with probability c_X_, after which the cleaved allele could be repaired via NHEJ to form an A3 allele with probability j_X_, or via homology directed repair to form a A2 allele with probability 1 − j_X_ (Supplementary Table 2), where X denotes the rates in males (X = M) or females (X = F). The probability of each gamete being produced from each parent is shown in Supplementary Table 3. When modelling population impacts using the empirical transmission rates observed at different temperatures, we assumed that LbCas12a activity, and therefore the cleavage probability (*c*), varied with temperature and that the probability of end-joining repair (j_X_) given cleavage was constant. j_X_ was estimated using empirical transmission rates (*d*) and the proportion of non-homed alleles that were NHEJ products (*u*) observed in crosses of male drive heterozygotes to WT females (Supplementary Table 2).

## Acknowledgments

We thank Alekos Simoni, Silke Fuchs and John Connolly for their valuable feedback. This work was supported in whole or in part by the Bill & Melinda Gates Foundation [Grant Number INV006610 “Target Malaria Phase II”] and Open Philanthropy (OPP1210755) (A.B. and A.C.).

## Author contributions

A.S. conceived the project; A.S. designed the research; A.S., L.M. and L.P. performed research; A.S and F.B analysed the data; K.W and A.B. performed mathematical modelling; A.S. wrote the original draft; A.S., F.B. and A.C. reviewed and edited the final manuscript with input from all authors; A.C. and A.B. acquired funding.

---

**Supplementary Table 1.**
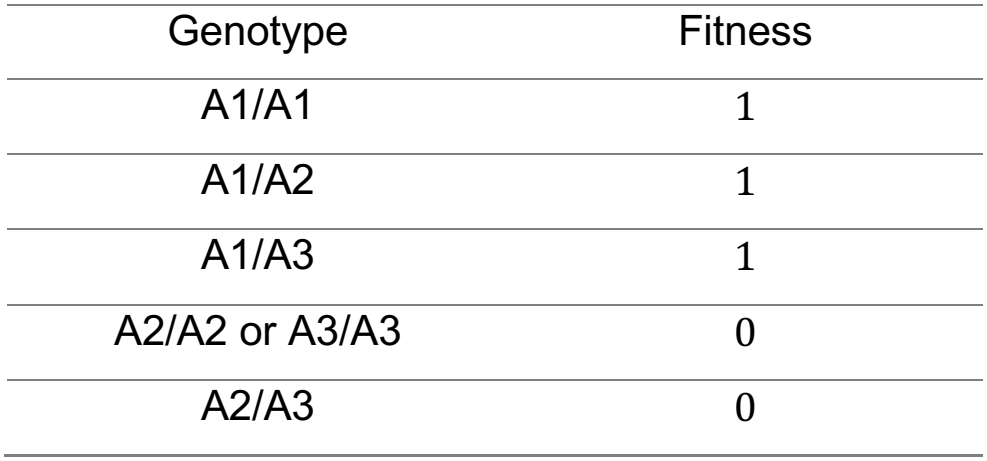
Genotype-specific fitness where A1 is the WT allele, A2 is the drive allele and A3 is the product of non-homologous end joining repair that is resistant to cleavage by *LbCas12a-AgCO^dsx^*.

| Genotype | Fitness |
|---|---|
| A1/A1 | 1 |
| A1/A2 | 1 |
| A1/A3 | 1 |
| A2/A2 or A3/A3 | 0 |
| A2/A3 | 0 |

**Supplementary Table 2.** Inheritance parameters used in the deterministic population model. Parameter values that influence transmission probabilities of the *LbCas12a-AgCO^dsx^* drive in heterozygote (A1/A2) parents, estimated at different temperatures (23°C, 26°C and 29°C). For each temperature, sex-specific values are given for males (M) and females (F) where applicable.

| Parameter | Description | Data Source | 23 | 26 | 29 |
|---|---|---|---|---|---|
| d | Proportion of offspring carrying the mutation | Experiment | M = 0.7227<br>F = 0.8050 | M = 0.8076<br>F = 0.9375 | M = 0.8779<br>F = 0.9721 |
| e | Probability of homing | 2*d* − 1 | M = 0.4454<br>F = 0.6100 | M = 0.6152<br>F = 0.8750 | M = 0.7558<br>F = 0.9442 |
| u | Proportion of non-homed chromosomes which are NHEJ | Experiment |  | 0.0058 |  |
| j | Probability of NHEJ given cleavage | $\frac{(1-e)u}{e+(1-e)u}$<br>Assuming:<br>d = 0.8076<br>u = 0.0058<br>From experiment | 0.00137 | 0.00137 | 0.00137 |
| c | Probability of cleavage | $1-\frac{e}{j}$ | M = 0.446<br>F = 0.611 | M = 0.616<br>F = 0.876 | M = 0.757<br>F = 0.946 |

**Supplementary Table 3.** Gamete table. The proportion of gametes of each genotype produced from each diploid genotype where *c_X_* is the probability of cleavage and *j_X_* is the probability a cleaved allele is repaired though non-homologous end joining, each of which can vary with sex (*X*).

| Parental genotype | A1 | A2 | A3 |
|---|---|---|---|
| A1A1 | 1 | 0 | 0 |
| A1A2 | 1/2 - c<sub>x</sub>/2 | -c<sub>x</sub> j<sub>x</sub>/2 + c<sub>x</sub>/2 + 1/2 | c<sub>x</sub> j<sub>x</sub>/2 |
| A1A3 | 1/2 | 0 | 1/2 |
| A2A2 | 0 | 1 | 0 |
| A2A3 | 0 | 1/2 | 1/2 |
| A3A3 | 0 | 0 | 1 |

## Supplementary figures

**Supplementary Fig. 1.**
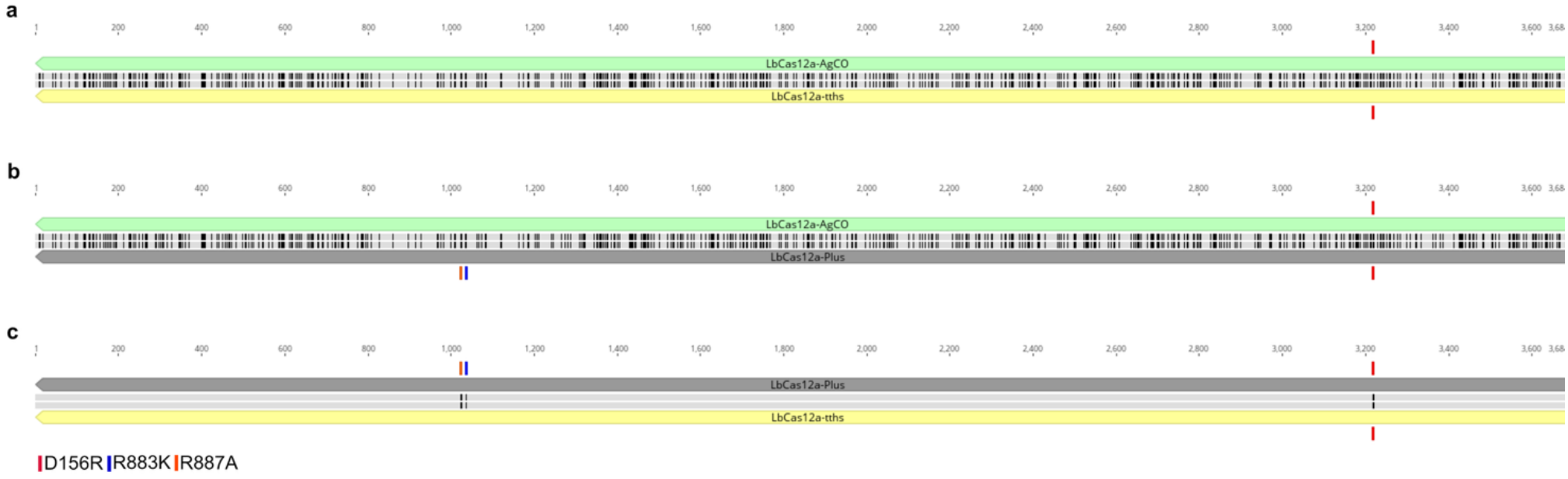
Nucleotide sequence comparison and mutation mapping of LbCas12a variants. **(a-c)** Pairwise nucleotide sequence alignments show the position of the engineered mutations (D156R, R883K and R887A) within the LbCas12a-AgCO (green) and LbCas12a-tths (yellow), and LbCas12a-Plus (grey) variants. **(a)** LbCas12a-AgCO vs. LbCas12a-tths shows 85.8% sequence identity. **(b)** LbCas12a-AgCO vs. LbCas12a-Plus shows 85.6% sequence identity. **(c)** LbCas12a-Plus vs. LbCas12a-tths shows 99.9% sequence identity. The nucleotide alignments (b), (c) and (d) are displayed in the 3’ to 5’ reverse complement orientation. Vertical black lines between LbCas12a variant sequences indicate nucleotide mismatches. Red callouts indicate the position of the D156R substitutions across all alignments. Blue and orange callouts denote the R883K and R887A substitutions unique to LbCas12a-Plus.

**Supplementary Fig. 2.**
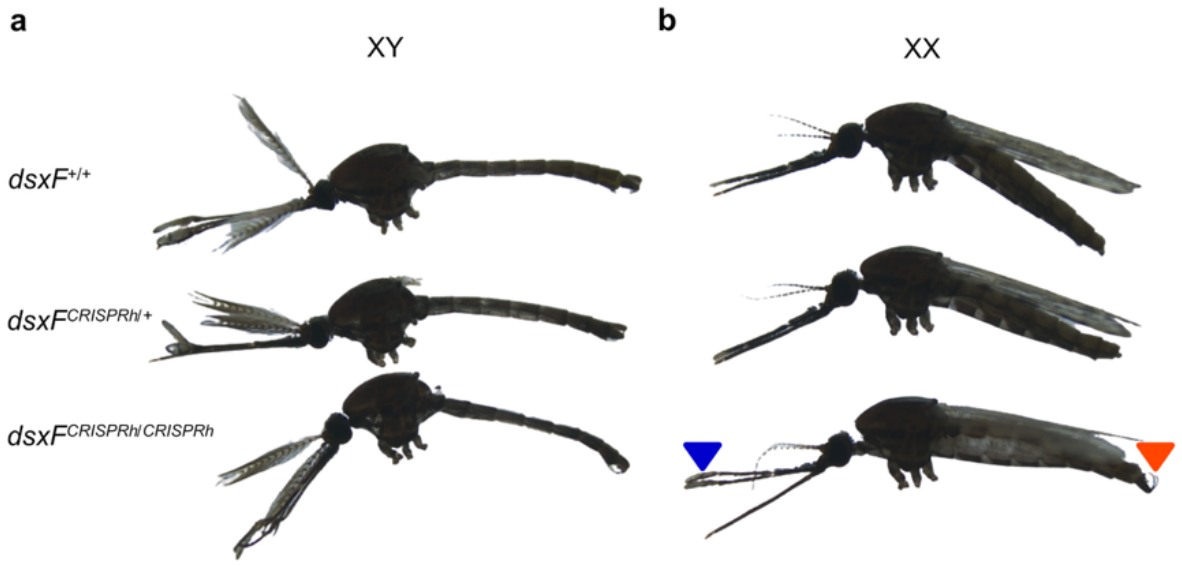
Morphological analysis of the *LbCas12a-AgCO^dsx^* gene drive individuals. **(a)** and **(b)** WT (*dsxF^+/+^*), heterozygous (*dsxF^CRISPRh/+^*) and homozygous (*dsxF^CRISPRh/CRISPRh^*) XY and XX individuals were morphologically analysed externally. Homozygous XX individuals (*dsxF^CRISPRh/CRISPRh^*) showed intersex anatomy carrying both male- and female-specific characteristics such as male-like palps (blue arrow heads) and dorsally rotated claspers (red arrow heads). XY individuals of all genotypes (*dsxF^+/+^*, *dsxF^CRISPRh/+^* and *dsxF^CRISPRh/CRISPRh^*) developed as normal males, while XX individuals with *dsxF^+/+^* and *dsxF^CRISPRh/+^* genotypes developed as normal females.

**Supplementary Fig. 3.**
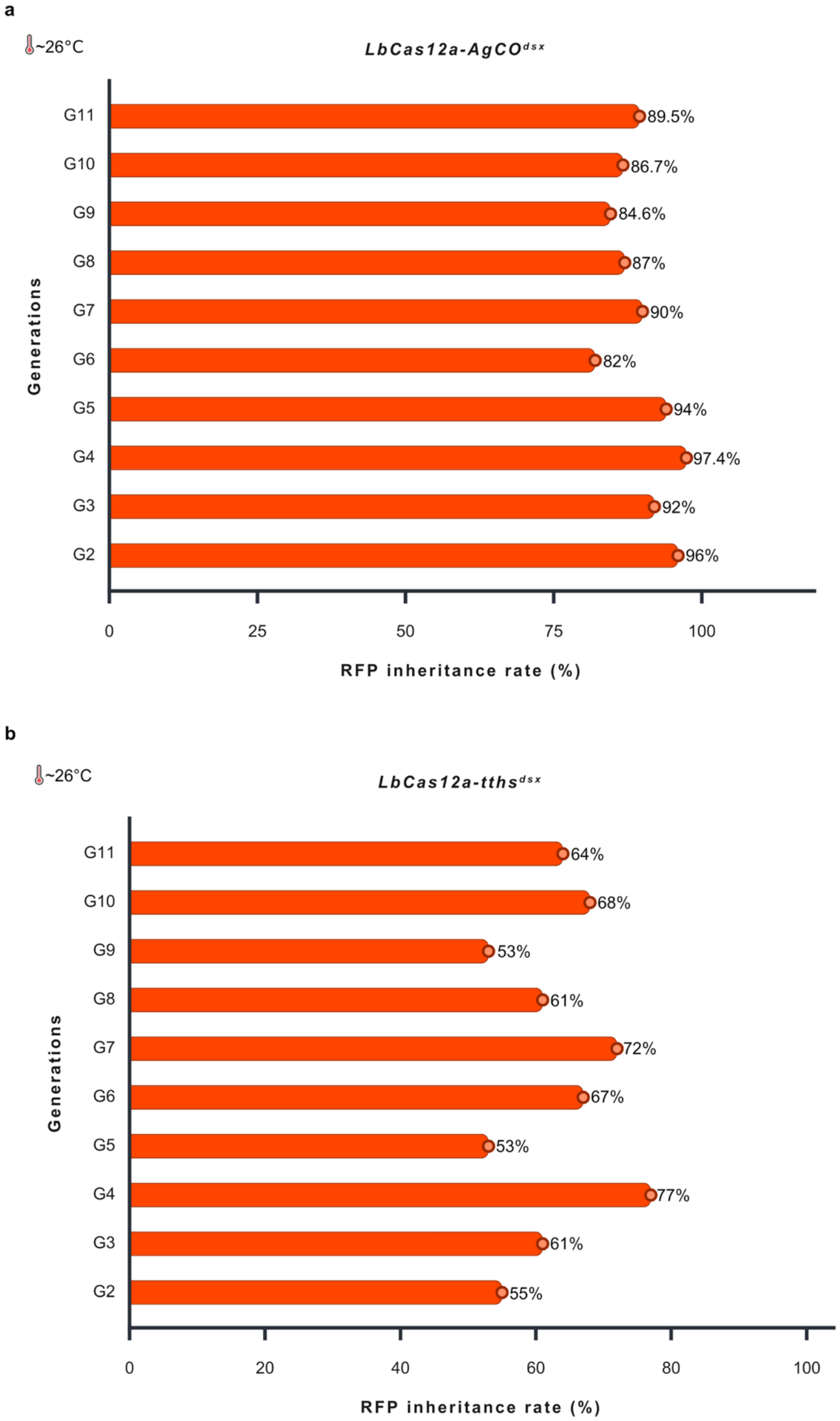
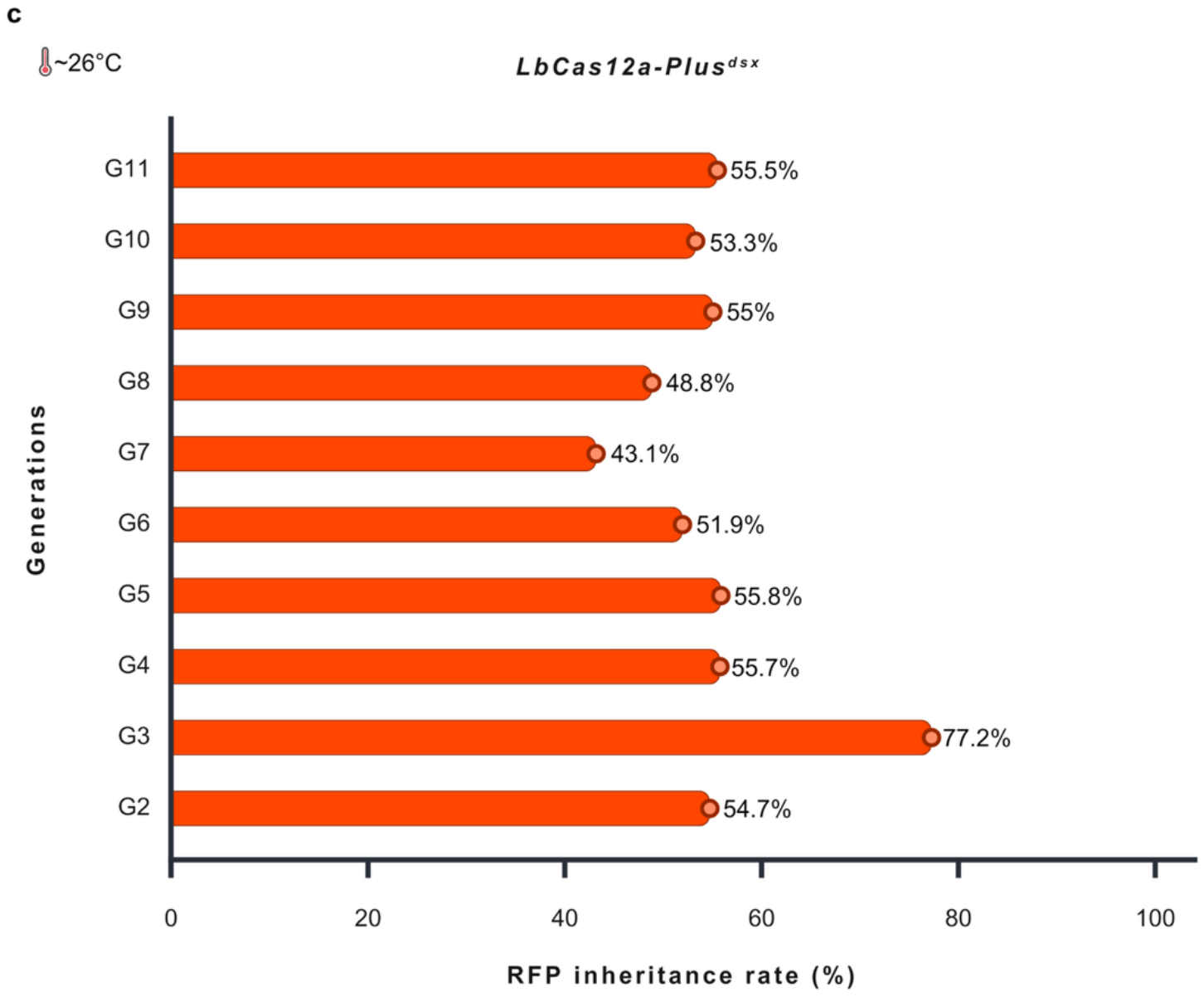
Inheritance of *dsxF^CRISPRh/+^* allele across three LbCas12a gene drive strains. **(a-c)** Transmission rates of the *dsxF^CRISPRh/+^* allele in *LbCas12a-AgCO^dsx^* **(a)** *LbCas12a-tths^dsx^* **(b)** and *LbCas12a-Plus^dsx^* **(c)** gene drive strains over ten successive generations (G2–G11). Inheritance was tracked by the presence of an RFP fluorescent marker linked to the drive allele in the progeny of heterozygous *dsxF^CRISPRh/+^* males crossed to WT females. *LbCas12a-AgCO^dsx^* consistently exhibited the highest super-Mendelian inheritance (mean = 89.9%), whereas *LbCas12a-tths^dsx^* (mean = 63.1%) and *LbCas12a-Plus^dsx^* (mean = 55.1%) showed lower and more variable inheritance rates. All three LbCas12a drive strains were maintained at ∼26°C in the cubicle. Horizontal bars (red) indicate the RFP inheritance rate observed in each generation and values next to each bars denote the corresponding percentages.

**Supplementary Fig. 4.**
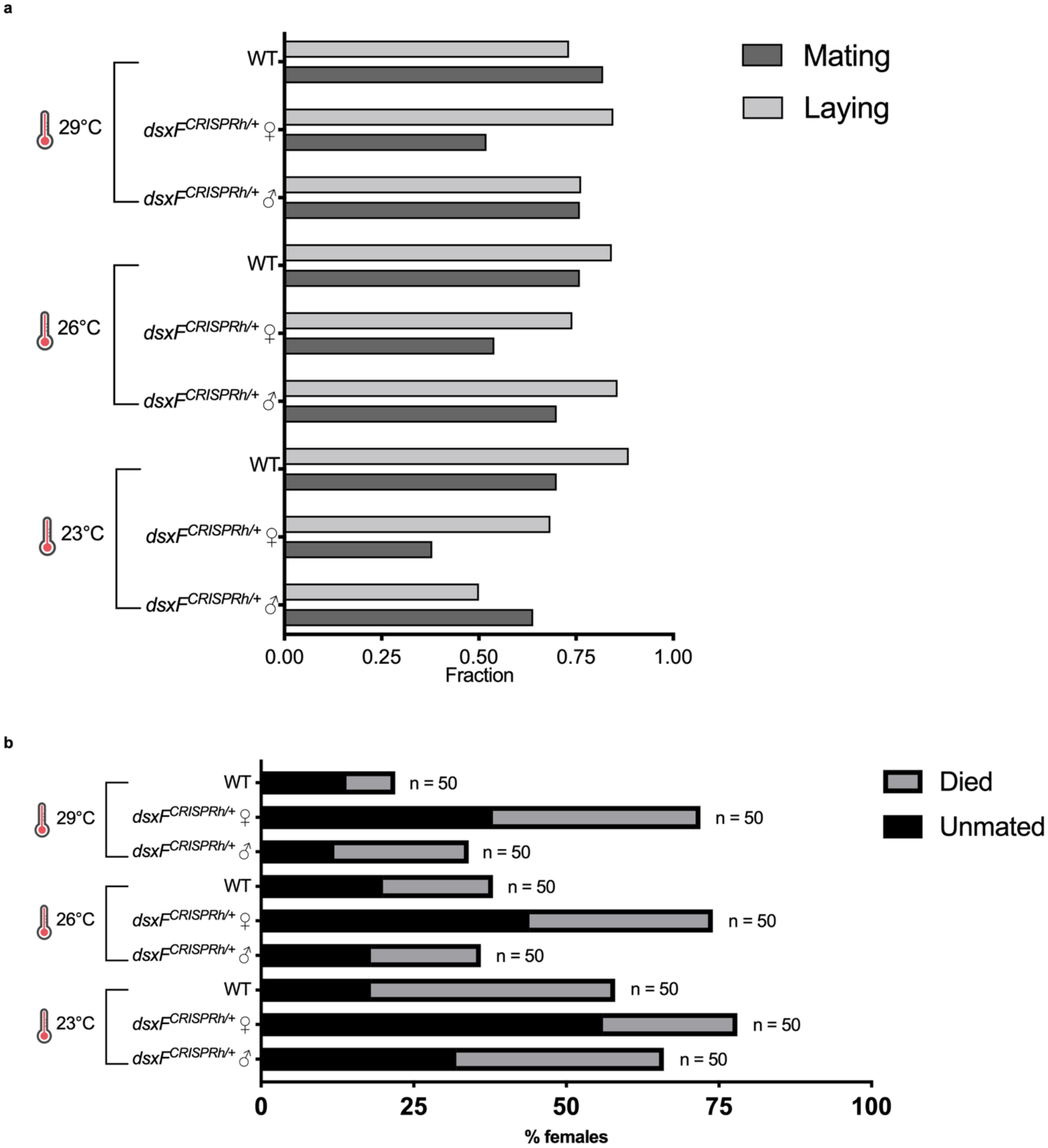
Assessment of mating success, egg-laying rate and combined unmated and dead female outcomes in the *LbCas12a-AgCO^dsx^* strain. **(a)** Fractions of females that successfully mated (dark grey) and egg-laid (light grey) following crosses involving WT mosquitoes or heterozygous *dsxF^CRISPRh/+^* males and females paired with WT counterparts at 29°C, 26°C and 23°C. Mating success and oviposition were assessed following blood feeding. **(b)** Combined percentage of unmated (black) and dead (grey) females recorded during the phenotypic assessment at 29°C, 26°C and 23°C. Each experimental group initially contained 50 females (n = 50). Horizontal stacked bars show the relative contributions of unmated and dead females to the combined outcome. WT mosquitoes were included as controls.

**Supplementary Fig. 5.**
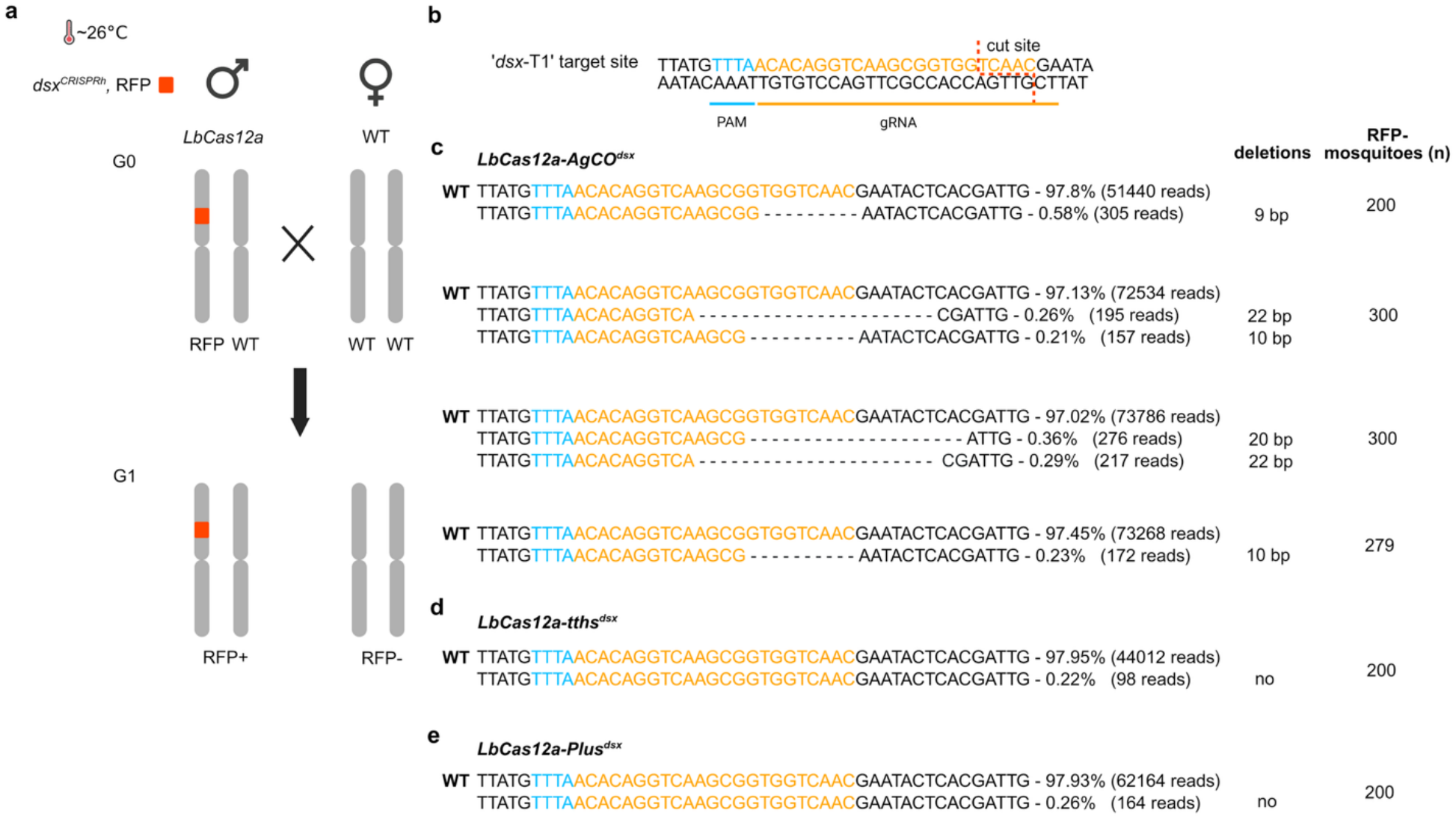
Analysis of NHEJ-mediated repair outcomes at the *dsx* target site. **(a)** Schematic of the experimental cross to assess germline LbCas12a activity at ∼26°C in the cubicle. G0 heterozygous *LbCas12a* males (carrying an RFP marker) were crossed to WT females. Non-drive G1 progeny (RFP-negative) were collected for pooled amplicon sequencing to identify mutated alleles that were cut by LbCas12a in the G0 germline but repaired via NHEJ rather than HDR. **(b)** The LbCas12a guide RNA (gRNA; orange) is designed to target the intron 4–exon 5 boundary in the LbCas12a target site (*dsx*-T1). The protospacer-adjacent motif (PAM) is highlighted in light blue, and the red dashed line marks the expected staggered cut site. **(c)** Deep sequencing analysis of four biological replicates of pooled RFP-negative G1 individuals (n = 200, 300, 300 and 279 per replicate) from *LbCas12a-AgCO^dsx^* strain revealed that the majority of sequencing reads correspond to the WT sequence (>97%). However, low-frequency NHEJ events were detected, including deletions ranging from 9 to 22 bp at the target site. Similar analysis was performed for G1 progeny (n = 200 each) from **(d)** *LbCas12a-tths^dsx^* and **(e)** *LbCas12a-Plus^dsx^* strains. In both cases, >97% of reads correspond to the WT sequence and no NHEJ-mediated deletions were observed among the sampled RFP-negative individuals. The total number of RFP-negative mosquitoes and sequencing reads analysed for each strain is indicated in the figure. NHEJ-mediated deletions are represented by black dashed lines.

**Supplementary Fig. 6.**
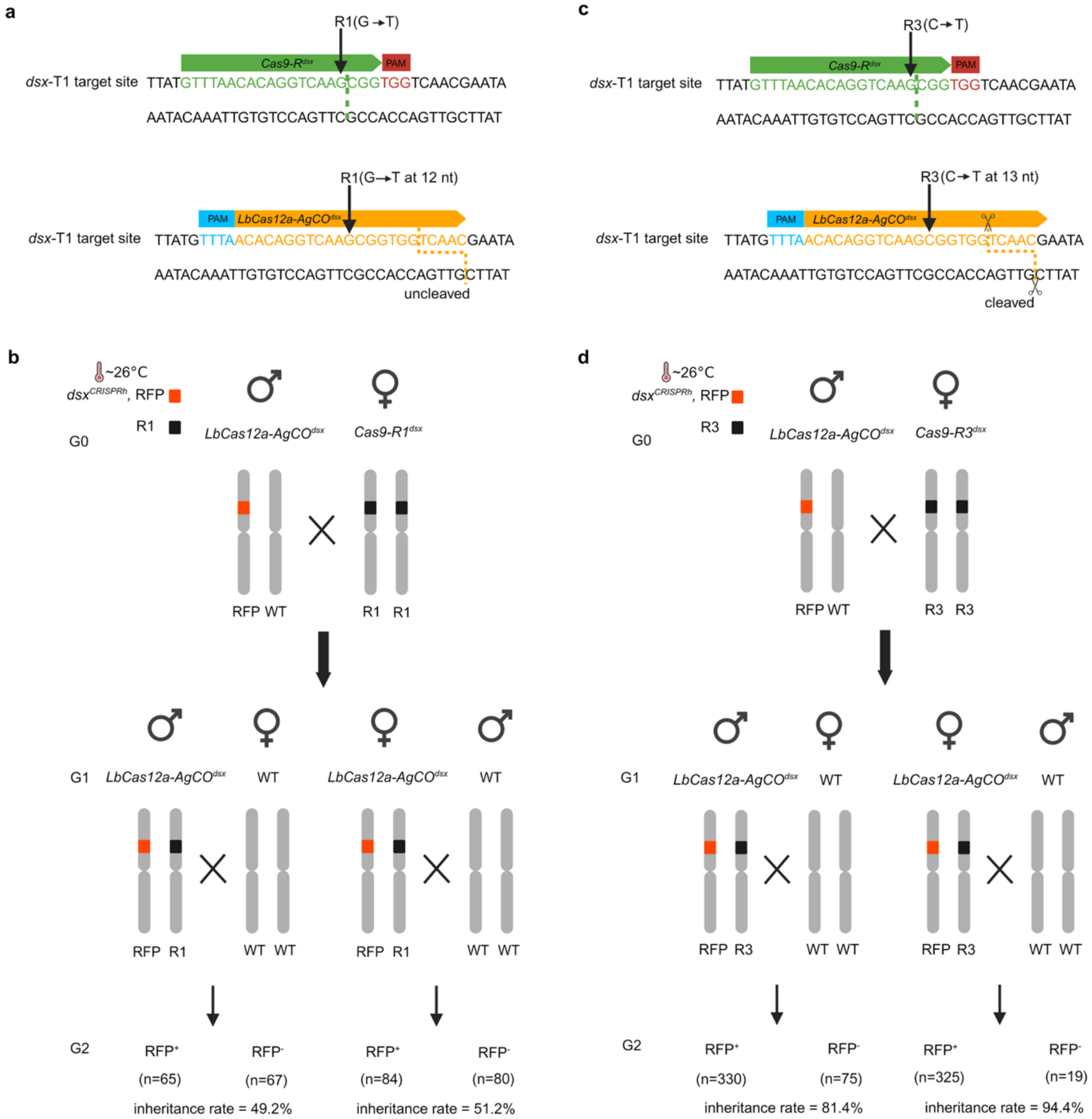
Inheritance outcomes of genetic crosses of *LbCas12a-AgCO^dsx^* strain with Cas9-resistant, *Cas9-R1^dsx^* and *Cas9-R3^dsx^* strains. **(a)** Schematic representation of *dsx* target site for Cas9 (green gRNA, red PAM) and LbCas12a (orange gRNA, blue PAM). The R1 allele contains a G→T substitution at nucleotide position 12 relative to the LbCas12a PAM. This mismatch prevents cleavage by LbCas12a, rendering the R1 allele resistant to the *LbCas12a-AgCO^dsx^* drive. **(b)** Genetic crosses used to assess LbCas12a activity against the R1 allele. In G0 generation, heterozygous *LbCas12a-AgCO^dsx^* males (RFP/WT) were crossed to homozygous *Cas9-R1^dsx^* females (R1/R1). G1 progeny carrying heterozygous *LbCas12a-AgCO^dsx^* (RFP/R1) were subsequently crossed to WT individuals. Inheritance of the drive allele in G2 followed Mendelian ratios, indicating no homing. The observed numbers for the heterozygous *LbCas12a-AgCO^dsx^* (RFP/R1) males crossed with the WT females were 65 RFP⁺ individuals and 67 RFP⁻ individuals (49.2% inheritance), whereas progeny from heterozygous *LbCas12a-AgCO^dsx^* (RFP/R1) females crossed with the WT males were 84 RFP⁺ and 80 RFP⁻ individuals (51.2% inheritance). **(c)** Schematic representation of the R3 allele, which harbors a C→T substitution at nucleotide position13 relative to the LbCas12a PAM. In contrast to R1, the R3 allele remains susceptible to cleavage by LbCas12a. **(d)** Genetic crosses assessing LbCas12a activity against the R3 allele. The same G0 and G1 crossing scheme was applied by crossing *LbCas12a-AgCO^dsx^* strain to *Cas9-R3^dsx^* (R3/R3) strain. G2 progeny exhibited super-Mendelian inheritance, indicating homing due to cleavage at the R3 site by LbCas12a. The observed numbers for the heterozygous *LbCas12a-AgCO^dsx^* (RFP/R3) males crossed with the WT females were 330 RFP⁺ and 75 RFP⁻ individuals (81.4% inheritance), whereas progeny from heterozygous *LbCas12a-AgCO^dsx^* (RFP/R3) females crossed with the WT males were 325 RFP⁺ and 19 RFP⁻ individuals (94.4% inheritance).

**Supplementary Fig. 7.**
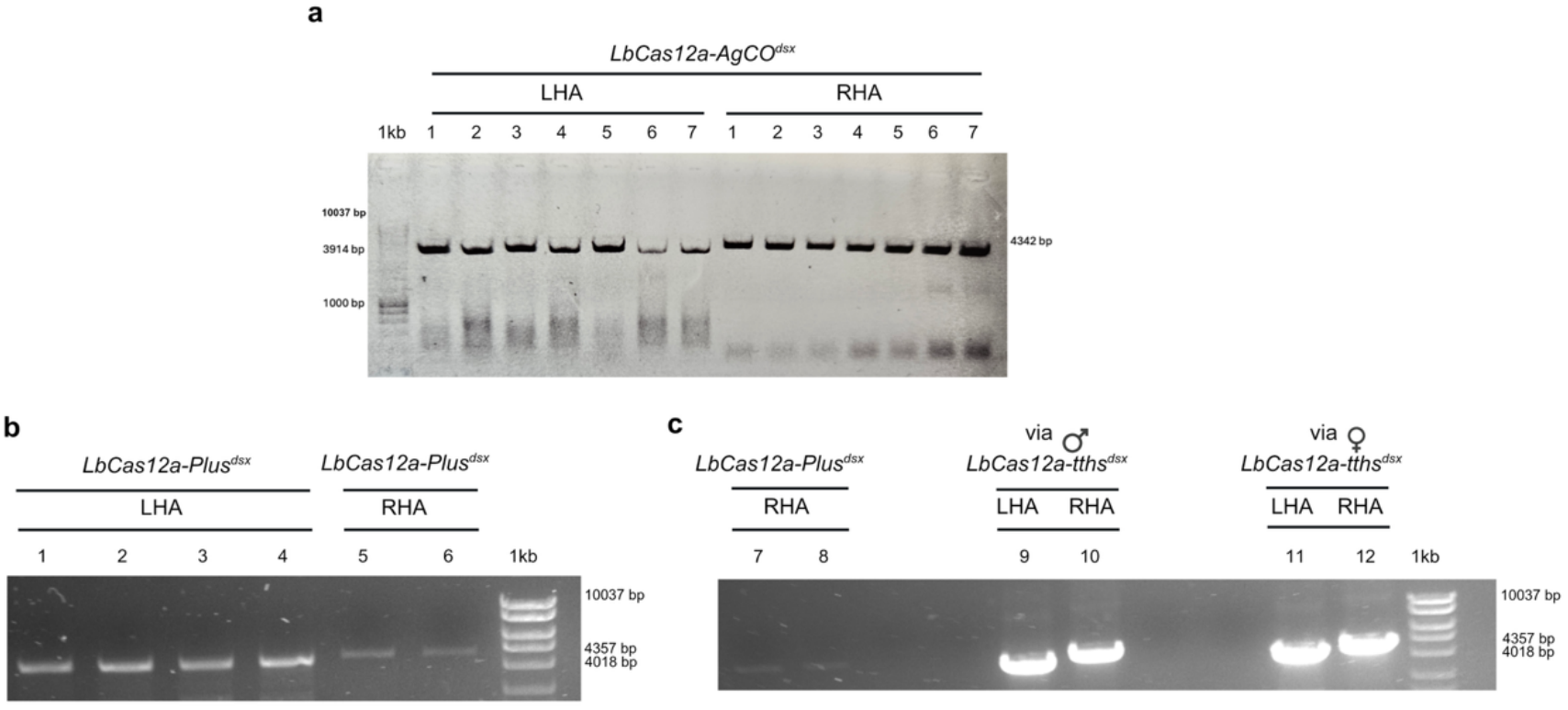
Molecular validation of the *LbCas12a-tths^dsx^* and *LbCas12a-Plus^dsx^* gene drive constructs targeting the female-specific isoform (*dsxF*) of *dsx*. (a) Molecular confirmation of successful RMCE-mediated integration of the best performing *LbCas12a-AgCO^dsx^* gene drive construct into the *dsx* docking site in G1 transgenic individuals. Site-specific integration of *LbCas12a-AgCO^dsx^* gene drive construct into *dsx* locus was confirmed in seven independent G1 transgenic individuals. PCR amplification was performed using primers specific to the left homology arm (LHA) and right homology arm (RHA) of the integrated locus. The predicted amplification products of 3914 bp (LHA) and 4342 bp (RHA) were detected in all seven individuals (lanes 1–7), indicating successful RMCE integration events. A 1kb DNA ladder is shown on the far left. **(b)** and **(c)** PCR verification of site-specific RMCE-mediated integrations at the *dsx* locus. Successful integrations were confirmed by amplifying both left and right homology arms of *dsx* in four independent G1 *LbCas12a-Plus^dsx^* transgenic individuals and in two independent G1 *LbCas12a-tths^dsx^* transgenic individuals produced via male and via female founders, respectively. Both *LbCas12a-tths^dsx^* and *LbCas12a-Plus^dsx^* constructs were generated using the same RMCE strategy described for *LbCas12a-AgCO^dsx^* in Fig. 1c.

## References

1. Burt, A. Site-specific selfish genes as tools for the control and genetic engineering of natural populations. Proc Royal Soc Lond Ser B Biological Sci 270, 921–928 (2003).

2. Bier, E. Gene drives gaining speed. Nat Rev Genet 23, 5–22 (2022).

3. Hammond, A. M. et al. The creation and selection of mutations resistant to a gene drive over multiple generations in the malaria mosquito. PLoS Genet. 13, e1007039 (2017).

4. Morianou, I. et al. Engineering resilient gene drives for sustainable malaria control by predicting, testing and overcoming target site resistance in Anopheles gambiae. PLOS Biol. 24, e3003879 (2026).

5. Hammond, A. et al. A CRISPR-Cas9 gene drive system targeting female reproduction in the malaria mosquito vector Anopheles gambiae. Nat Biotechnol 34, 78–83 (2016).

6. Habtewold, T. et al. Gene-drive-capable mosquitoes suppress patient-derived malaria in Tanzania. Nature 649, 442–448 (2026).

7. Scali, C., Catteruccia, F., Li, Q. & Crisanti, A. Identification of sex-specific transcripts of the Anopheles gambiae doublesex gene. J Exp Biol 208, 3701–3709 (2005).

8. Kyrou, K. et al. A CRISPR–Cas9 gene drive targeting doublesex causes complete population suppression in caged Anopheles gambiae mosquitoes. Nat Biotechnol 36, 1062–1066 (2018).

9. Yadav, A. K., et al. CRISPR/Cas9-based split homing gene drive targeting doublesex for population suppression of the global fruit pest Drosophila suzukii. Proc. Natl. Acad. Sci. 120, e2301525120 (2023).

10. Chen, W., Guo, J., Liu, Y. & Champer, J. Population suppression by release of insects carrying a dominant sterile homing gene drive targeting doublesex in Drosophila. Nat. Commun. 15, 8053 (2024).

11. Xu, X. et al. Gene drive-based population suppression in the malaria vector Anopheles stephensi. Nat. Commun. 16, 1007 (2025).

12. Hammond, A. et al. Regulating the expression of gene drives is key to increasing their invasive potential and the mitigation of resistance. Plos Genet 17, e1009321 (2021).

13. Hammond, A. et al. Gene-drive suppression of mosquito populations in large cages as a bridge between lab and field. Nat. Commun. 12, 4589 (2021).

14. Juste, S. S., Okamoto, E. M., Nguyen, C., Feng, X. & Amo, V. L. D. Next-generation CRISPR gene-drive systems using Cas12a nuclease. Nat. Commun. 14, 6388 (2023).

15. Paul, B. & Montoya, G. CRISPR-Cas12a: Functional overview and applications. Biomed. J. 43, 8–17 (2020).

16. Collier, T. C., Lee, Y., Mathias, D. K. & Amo, V. L. D. CRISPR-Cas9 and Cas12a target site richness reflects genomic diversity in natural populations of Anopheles gambiae and Aedes aegypti mosquitoes. BMC Genom. 25, 700 (2024).

17. Zetsche, B. et al. Cpf1 Is a Single RNA-Guided Endonuclease of a Class 2 CRISPR-Cas System. Cell 163, 759–771 (2015).

18. Lewis, I. C., Yan, Y. & Finnigan, G. C. Analysis of a Cas12a-based gene-drive system in budding yeast. Access Microbiol. 3, 000301 (2021).

19. Schindele, P. & Puchta, H. Engineering CRISPR/LbCas12a for highly efficient, temperature-tolerant plant gene editing. Plant Biotechnol. J. 18, 1118–1120 (2020).

20. Port, F., Starostecka, M. & Boutros, M. Multiplexed conditional genome editing with Cas12a in Drosophila. Proc. Natl. Acad. Sci. 117, 22890–22899 (2020).

21. Liu, P. et al. Enhanced Cas12a editing in mammalian cells and zebrafish. Nucleic Acids Res. 47, gkz184-(2019).

22. Huang, H. et al. Engineered Cas12a-Plus nuclease enables gene editing with enhanced activity and specificity. BMC Biol. 20, 91 (2022).

23. Burt, A. & Deredec, A. Self-limiting population genetic control with sex-linked genome editors. Proc. R. Soc. B: Biol. Sci. 285, 20180776 (2018).

24. Misiurina, M. A. et al. New PAM Improves the Single-Base Specificity of crRNA-Guided LbCas12a Nuclease. Life 12, 1927 (2022).

25. Murugan, K., Seetharam, A. S., Severin, A. J. & Sashital, D. G. CRISPR-Cas12a has widespread off-target and dsDNA-nicking effects EDITORS’ PICK: Cas12a nickase activities. J. Biol. Chem. 295, 5538–5553 (2020).

26. Swarts, D. C. & Jinek, M. Cas9 versus Cas12a/Cpf1: Structure–function comparisons and implications for genome editing. Wiley Interdiscip. Rev.: RNA 9, e1481 (2018).

27. Jeon, Y. et al. Direct observation of DNA target searching and cleavage by CRISPR-Cas12a. Nat. Commun. 9, 2777 (2018).

28. Champer, S. E. et al. Computational and experimental performance of CRISPR homing gene drive strategies with multiplexed gRNAs. Sci. Adv. 6, eaaz0525 (2020).

29. Oberhofer, G., Ivy, T. & Hay, B. A. Behavior of homing endonuclease gene drives targeting genes required for viability or female fertility with multiplexed guide RNAs. Proc. Natl. Acad. Sci. 115, E9343–E9352 (2018).

30. Nguyen, C., Omotayo, A. I., Juste, S. S., Feng, X. & Amo, V. L. D. A temperature-sensitive CRISPR-Cas12a system for sterile insect technique. Nat. Commun. 16, 9677 (2025).

31. Tolosana, I., et al. A Y chromosome-linked genome editor for efficient population suppression in the malaria vector Anopheles gambiae. Nat. Commun. 16, 206 (2025).

32. Simoni, A. et al. A male-biased sex-distorter gene drive for the human malaria vector Anopheles gambiae. Nat. Biotechnol. 38, 1054–1060 (2020).

33. Galizi, R. et al. A synthetic sex ratio distortion system for the control of the human malaria mosquito. Nat. Commun. 5, 3977 (2014).

34. Anderson, M. A. E. et al. A multiplexed, confinable CRISPR/Cas9 gene drive can propagate in caged Aedes aegypti populations. Nat. Commun. 15, 729 (2024).

35. Fuchs, S., Nolan, T. & Crisanti, A. Mosquito transgenic technologies to reduce plasmodium transmission. Methods Mol Biology 923, 601–622 (2012).

36. Volohonsky, G. et al. Tools for Anopheles gambiae Transgenesis. G3 Genes Genomes Genetics 5, 1151–1163 (2015).

